# Infection-induced lipid modulation is diet and pathogen specific

**DOI:** 10.64898/2026.12.15.774125

**Authors:** Brynley J. Davies, Jack K. Waters, Stephen J. Blake, Ella Haracic, Long Yu, Manon Janet-Maitre, Sonja Frolich, Maoge Zang, Saleh Alquethamy, Mackenzie R. Skinner, Andrew Foulis, Marten Snel, Mario F. Feldman, Sara J. Fraser-Miller, Vincent Bulone, David J. Lynn, Paul Trim, Claudia Trappetti, Bart A. Eijkelkamp

**Affiliations:** College of Science and Engineering, Flinders University, Bedford Park, South Australia, Australia; South Australian Health and Medical Research Institute (SAHMRI), Adelaide, South Australia, Australia; College of Medicine and Public Health, Flinders University, Bedford Park, South Australia, Australia; Department of Molecular Microbiology, School of Medicine, Washington University in St. Louis, St. Louis, MO, USA; School of Biological Sciences, College of Science, Adelaide University, Adelaide, South Australia, Australia; Medical International School, UniCamillus, Rome, Italy

**Keywords:** Liver lipids, lipid droplets, ppar-alpha, ppar-gamma, *A. baumannii*, *K. pneumoniae*, *S. pneumoniae*, spatial lipidomics, adipose tissue, fish oil

## Abstract

Infection places major metabolic demands on the host and triggers changes in lipid handling across tissues. The liver acts as a central regulator of lipid transport, storage, and inflammatory activation. However, the clinical outcomes associated with lipid shifts during systemic infection are inconsistent, and the impact of diet is largely unknown. We investigated these relationships in a mouse model of infection using distinct dietary lipid interventions. Hepatic lipid load, transcriptional reprogramming and infection severity differed by diet and infectious agent. Most strikingly, omega-3 fatty acids could improve or worsen clinical presentation, depending on the infecting organism. We identified host and microbial factors that underscore these differences, highlighting the ability of the pathogen to proliferate in adipose tissue and lipid breakdown, as major determinants of systemic lipid responses. These novel findings into the role of the adipose tissue-liver axis inform opportunities for personalised interventions tailored to the host metabolic status during bacterial sepsis.

## Introduction

Infectious bacterial diseases represent a major public health concern, exacerbated by the global crisis of antimicrobial resistance. The declining efficacy of our existing armamentarium has intensified the need to understand not only the mechanisms of bacterial pathogenesis, but also the host responses that determine infection outcomes. Infection imposes substantial metabolic demands on the host,^1^ requiring the redistribution of nutrients to support immune activation, acute phase responses,^2^ tissue repair, and defence against the invading pathogens.^3^ A major aspect of the host’s metabolic response to infection is the remodelling of lipids. These adaptations are coordinated systemically; adipose tissue deposits release stored lipids into circulation as free fatty acids, and the liver subsequently acts as a central control site to induce lipid degradation, storage or repackaging for continued circulation and distribution to other tissues.^4^ During infection, host lipid pathways may be remodelled to provide energy substrates, generate inflammatory and pro-resolving lipid mediators, alter membrane composition, support immune cell function and sequester potentially toxic lipid species. Hepatic fatty acid oxidation, triacylglycerol (TAG) storage, lipoprotein metabolism and lipid droplet formation may therefore represent active components of the host response rather than passive consequences of disease.^5,6^ Consistent with this, disruption of hepatic lipid utilisation pathways, including those regulated by peroxisome proliferator activated receptor alpha (PPARα), has been associated with impaired metabolic adaptation and adverse outcomes during sepsis.^7,8^ However, the factors determining whether infection associated lipid remodelling is protective or maladaptive remain incompletely resolved. Two variables of relevance are the identity of the invading pathogen and the preexisting lipid landscape established by, for example, diet.

Pathogen identity has previously been highlighted as influential on the host response to infection. Metabolomic analyses have shown that infection induced metabolic signatures differ both within^9^ and across Gram status.^10^ Lipid centric studies, however, remain more limited. Respiratory infection with different bacterial and viral pathogens induced distinct bioactive signalling lipid profiles, including oxylipins and sphingolipid derivatives with immunomodulatory functions.^11^ Together, these findings suggest that lipid homeostatic responses to infection may not represent a generic consequence of inflammation, but instead may vary according to pathogen specific interactions with host metabolism.

Dietary lipid variation represents another factor contributing to the shaping of the host lipid landscape before infection occurs. Differences in the fatty acid length, desaturation and the position of the carbon-carbon double bonds influence tissue lipid compositions, circulating lipid availability, membrane phospholipid pools, lipid mediator precursors, nuclear receptor signalling and immune cell function.^12,13^ Lipid modulation therapies have therefore attracted interest as potential adjunctive strategies for improving infection outcomes, especially those involving fish oil derived ω 3 (ω 3) polyunsaturated fatty acids (PUFAs). Clinical evidence for the efficacy of such interventions remains conflicted. A meta analysis of randomised control trials (RCTs) and a narrative review concluded that mortality benefits in sepsis are uncertain, in part due to heterogeneity in study design and overall evidence quality.^14,15^ However, subsequent analyses have suggested potential benefit in specific clinical contexts, including reduced mortality associated with parenterally administered fish oil in adult sepsis^16^ and an association between higher baseline circulating ω 3 index and lower long term risk of sepsis hospitalisation.^17^ Preclinical infection models similarly suggest that dietary lipid interventions can alter bacterial infection outcomes, but that these effects are context dependent. Enrichment with ω 3 PUFAs has been reported to improve outcomes such as survival, bacterial burden and inflammatory resolution in mice challenged intraperitoneally with *Klebsiella pneumoniae*,^18^ intravenously with *Staphylococcus aureus*^19^ and intratracheally with *Pseudomonas aeruginosa*^20^ whereas comparable benefits were not consistently observed following intraperitoneal infection with *Streptococcus pneumoniae*.^21^ Further, recent work has revealed the beneficial impact of this kind of intervention on enteric infections with *Escherichia coli*,^22^ *Salmonella enterica*^23^ and *Vibrio parahaemolyticus*.^24^ These findings indicate that dietary lipid interventions can modify infection dynamics, but also that their effects may not be universal among pathogens. Further, bacterial pathogens have been demonstrated to actively engage lipids in their environments,^25,26^ both as scavenged resources^27^ and as antimicrobial agents.^28^ As the level of this engagement varies among bacterial and lipid species, it follows that interactions between pathogens and their lipid environments will also vary.

Despite this growing body of work, most studies investigating dietary lipid intervention during bacterial infection have focussed on host survival, bacterial burden and inflammatory endpoints. Comparatively little attention has been given to how dietary lipid background alters lipid homeostasis during infection, particularly in metabolic organs such as the liver and adipose tissue. This study reveals how host lipid homeostatic responses shift in a pathogen-specific fashion. These fluxes appeared to be coordinated to support host resistance to infection and its pathological impacts. Our work also demonstrated that diet-induced changes in the lipid landscape dictate infection outcome, whereby fish oil resulted in favourable outcomes following infection with a multidrug-resistant *Acinetobacter baumannii* model strain. However, the same diet imparted detrimental impacts during infection with a hypervirulent *K. pneumoniae* strain. This study provides mechanistic insight into the highly variable impacts of fat during infection in clinical data.

## Results

### Dietary lipid intervention impacts lipid mobilisation and A. baumannii infection dynamics

To study the impact of dietary composition on *A. baumannii* infection dynamics, we maintained mice on three diets with an emphasis on inducing distinct lipid compositions (Figure 1A). BALB/c mice were fed a low-fat diet balanced in saturated and unsaturated fats (5% canola oil), or diets enriched with saturated fat (15% lard) or ω 3 PUFAs (15% fish oil), for four weeks prior to post-mortem analyses. Dietary intake remained consistent across the intervention period and the diets’ nutritional divergences did not induce differences in the weight of the mice (Figure 1B). The lard diet saw the greatest impact on mobilisation of lipids into the bloodstream through lipoprotein concentration, which was higher for lard than the other diets (Figure 1C), reflected especially in high density lipoproteins (Figure S1A). This was not observed for the fish oil diet, which despite the elevated fat concentration resulted in circulating lipid conventions comparable to that of animals on the low-fat diet. As this indicates that differences induced by dietary fat were foremost via distinct lipid speciation rather than total fat intake, the relative abundance of fatty acid species was analysed (Figure 1D). Indeed, significantly greater amounts of omega-3 (ω-3) PUFAs, namely eicosapentaenoic acid (C20:5ω-3; EPA) and docosahexaenoic acid (C22:6ω-3; DHA), were found in circulation in fish oil fed mice.

**Figure 1:**
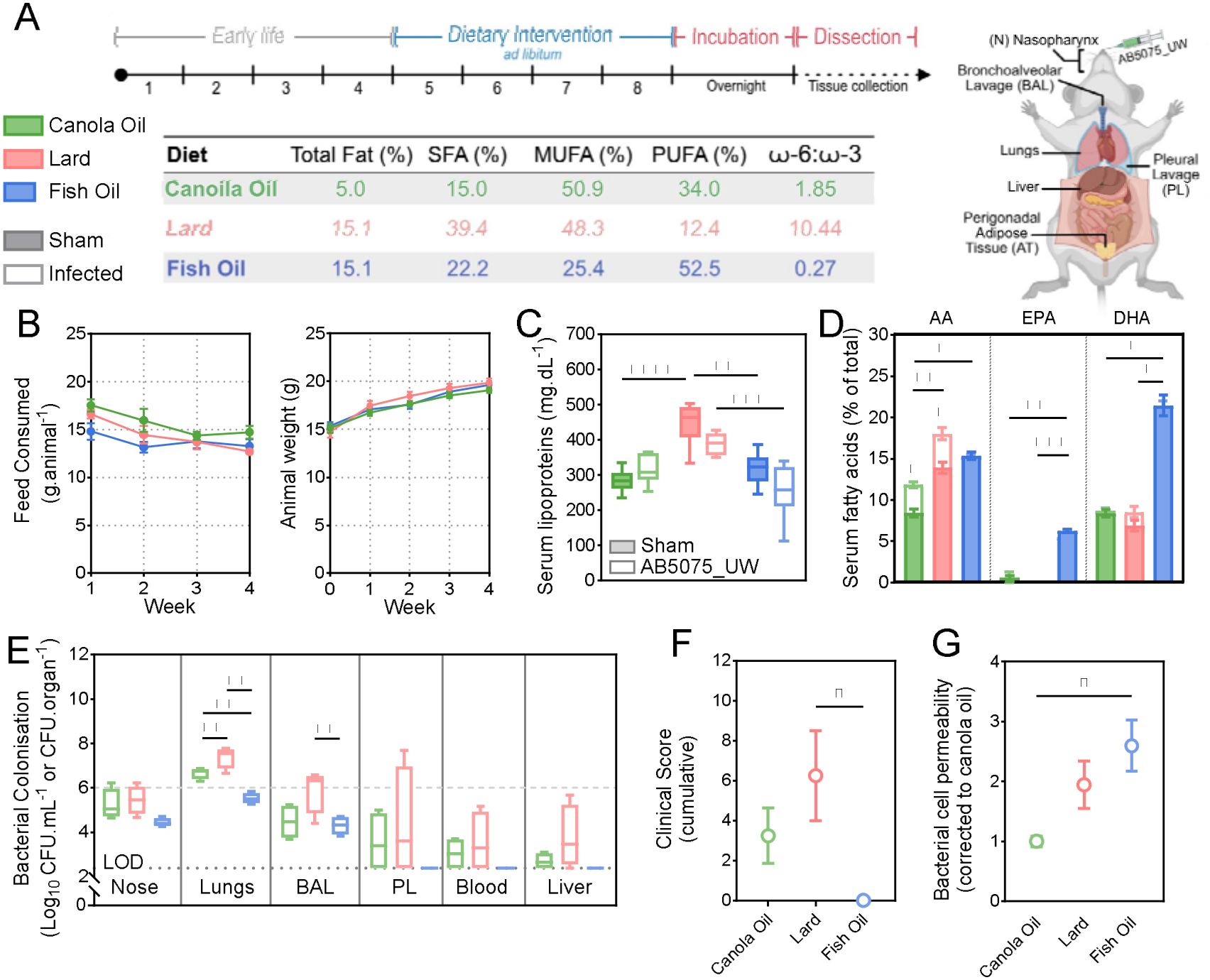
Dietary lipid intervention impacts *Acinetobacter baumannii* infection dynamics. **(A)** The timeline of the dietary intervention infection model applied in this study. At 4 weeks of age, female BALB/c weanlings were maintained on one of three diets of specified fat content (defined by GC-MS) for 4 weeks prior to intranasal instillation and overnight incubation of *A. baumannii* AB5075_UW at a dose of 2 × 10^8^ colony forming units (CFU) unless otherwise specified. Diagrammatic representation of niches harvested during dissections (made with BioRender). **(B)** Consumption of feed (*n* = 5) and animal weight (*n* = 20) were monitored weekly. **(C)** Total blood lipoproteins derived from the blood of sham-treated (dark boxes, black whiskers) and infected (light boxes, coloured whiskers) mice (*n* = 6). **(D)** Relative abundance of arachidonic acid (C20:4ω-6; AA), eicosapentaenoic acid (C20:5ω-3; EPA) and docosahexaenoic acid (C22:6ω-3; DHA) in the blood of sham-treated (dark column, no boarder) and infected (light column, thick boarder) mice (*n* = 4). Asterisks with underlining indicate significance in differences between sham-treated diet groups; separate asterisks indicate significance in differences between sham and infected. **(E)** Post challenge AB5075_UW colonisation across systemic host niches was measured by CFU enumeration following inoculation with 1 × 10^6^ CFU (*n* = 4). The lower dotted line indicates the limit of detection (LOD) and the upper dotted line indicates the inoculum concentration. BAL = bronchoalveolar lavage, PL = pleural lavage. **(F)** Clinical scores of mice were assessed immediately prior to euthanasia (*n* = 4). Symptoms assessed included reluctance to move, hunched posture, ruffled coat, sunken eyes and laboured breathing. **(G)** Bacterial cell viability was assayed by flow cytometric analysis of SYTOX Green fluorescence of bacteria isolated from the pleural lavage (*n* = 7). Data were analysed by **(B)** two-way ANOVA with Šidák’s post hoc test, or **(C-G)** by one-way ANOVA Tukey’s post hoc test or Šidák’s post hoc test where pairwise comparisons were preselected. * = p< 0.05, ** = p < 0.01, *** = p < 0.001, **** = p < 0.0001.

We then subjected this model of dietary intervention to infection with *A. baumannii*. Following the four-week dietary period, each mouse was intranasally instilled with strain AB5075_UW at an inoculum of 2 × 10^8^ colony forming units (CFU), followed by a 20 hour incubation period preceding euthanasia and dissection. It was found that the excess DHA in fish oil-fed animals stabilised PUFA abundance and, specifically, it corresponded with a lack of increased ω-6 PUFA arachidonic acid (C20:4ω-6; AA) following infection, as observed in the other dietary groups (Figure 1D). The abundance of the other fatty acid species found in circulation revealed only mild changes in the response to infection, and these were diet specific (Figure S1B).

The impact of dietary lipid intervention on bacterial colonisation was investigated by enumerating CFUs. At a high intranasal inoculum dose used throughout this study to observe the host’s metabolic responses to infection (2 × 10^8^ CFU per animal), a reduction in bacterial burden was observed in the niches local to the inoculation site in fish oil-fed animals (*i.e.* nasopharynx and lungs), as well as the blood (Figure S1C). To more explicitly reveal the impact of dietary intervention on the colonisation potential of the pathogen, a lower dose (2 × 10^6^ CFU per animal) was instilled in mice fed these diets (Figure 1E). In the niches that represent a systemic infection (*i.e.* blood, liver, PL) and in the lungs and bronchoalveolar lavage (BAL), a clear reduction in colonisation was observed in the fish oil mice. This corresponded to a significant reduction in the manifestation of clinical symptoms in the fish oil fed mice (Figure 1F), assessed at 20 hours post challenge. Animals on the lard diet trended towards worse clinical outcomes and bacterial burden as compared to those on the canola oil diet, with significant differences observed in lung colonisation in the low-dose challenge model (Figure 1E).

Invading bacteria were isolated from the pleural lavage (PL) and immediately subjected to flow cytometry to assess cellular viability, without *ex vivo* propagation (Figure 1G). Bacteria were stained with SYTOX Green, the fluorescence of which, when stimulated by DNA intercalation, can act as an indicator of envelope permeability.^28^ AB5075_UW cells isolated from mice fed fish oil fluoresced significantly higher than those from the low-fat diet. This suggests that their envelopes may be compromised, despite the similar counts of AB5075_UW cells and leukocytes in the pleural lavage between diet groups, following high-dose challenge (Figure S1D&E). Together, these data indicate that both the circulatory lipid landscape of the host and the colonisation potential of *A. baumannii* are responsive to the dietary interventions studied here.

### Dietary lipid intake influences the lung lipid micro-environment

The lung is a lipid-rich environment, with diverse lipid species associated with distinct micro-environments. Here we sought to interrogate how diet and infection influenced the pulmonary lipid landscape, as *A. baumannii* is known to be susceptible to exogenous fatty acids.^28^ Fatty acid profiling revealed diet-specific changes in lung tissue in mice fed fish oil, hallmarked by a significantly higher abundance of DHA (Figure S2A). No major differences in the distribution of fatty acids were observed in mice consuming the lard *vs* canola oil diets. Following *A. baumannii* infection, shifts in the fatty acid profiles were marginal (Figure S2A). Similarly, pulmonary lipidomes were foremost dictated by diet, with infection inducing relatively minor deviations (Figure S2B). Despite the lack of global lipid changes, the lung tissue is anatomically heterogenous, hence, we sought to gain greater insight into the lipids in specific areas via spatial lipidomics (2D-MALDI). As observed via the analyses of lung homogenates, a uniform manifold approximation and projection (UMAP) analysis of the parenchymal lipidomes revealed significant segregation in sham-infected animals on the fish oil diet, compared to those on diets enriched with canola oil or lard (Figure 2A). However, these analyses also revealed that the lipid composition of the bronchiolar lining is vastly distinct to the parenchyma, but only in the animals on the canola oil and lard diets. The impact of infection on the local lipidomes was also specific to the dietary status. The lipidomic shift of the parenchyma following infection was most dramatic in the animals on the canola oil diet. Interestingly, the lipidomes of the bronchiolar lining became near indistinguishable from that of the parenchyma in infected animals on the canola oil and lard diets. Although unique lipidomes could be discerned in the parenchyma and bronchiolar lining of sham and infected animals on the fish oil diets, less dramatic differences were seen overall across this dietary group. This may be due to the propensity of bronchiolar lipids to increase in their polyunsaturated status following infection.^29,30^ Considering the baseline lipid composition was already heavily polyunsaturated via dietary intervention, spatial differentiation and infection demonstrated only relatively minor deviations. An example lipid species with an ω-3 PUFA tail is PI 40:6 (C18:0 + C22:6ω-3), which demonstrated responsiveness to infection, but indeed only in the bronchiolar lining (Figure 2B). In contrast, PI 38:4, a lipid with an ω-6 PUFA tail (C18:0 + C20:4ω-6), was more strongly associated with bronchiolar lining of animals on the lard diet, but infection resulted in a reduced abundance in this niche and dietary group (Figure 2C). Potentially supporting resistance to *A. baumannii* infection in this model, the animals on the fish oil diet showed a minor increase in bronchiolar PI 38:4.

**Figure 2:**
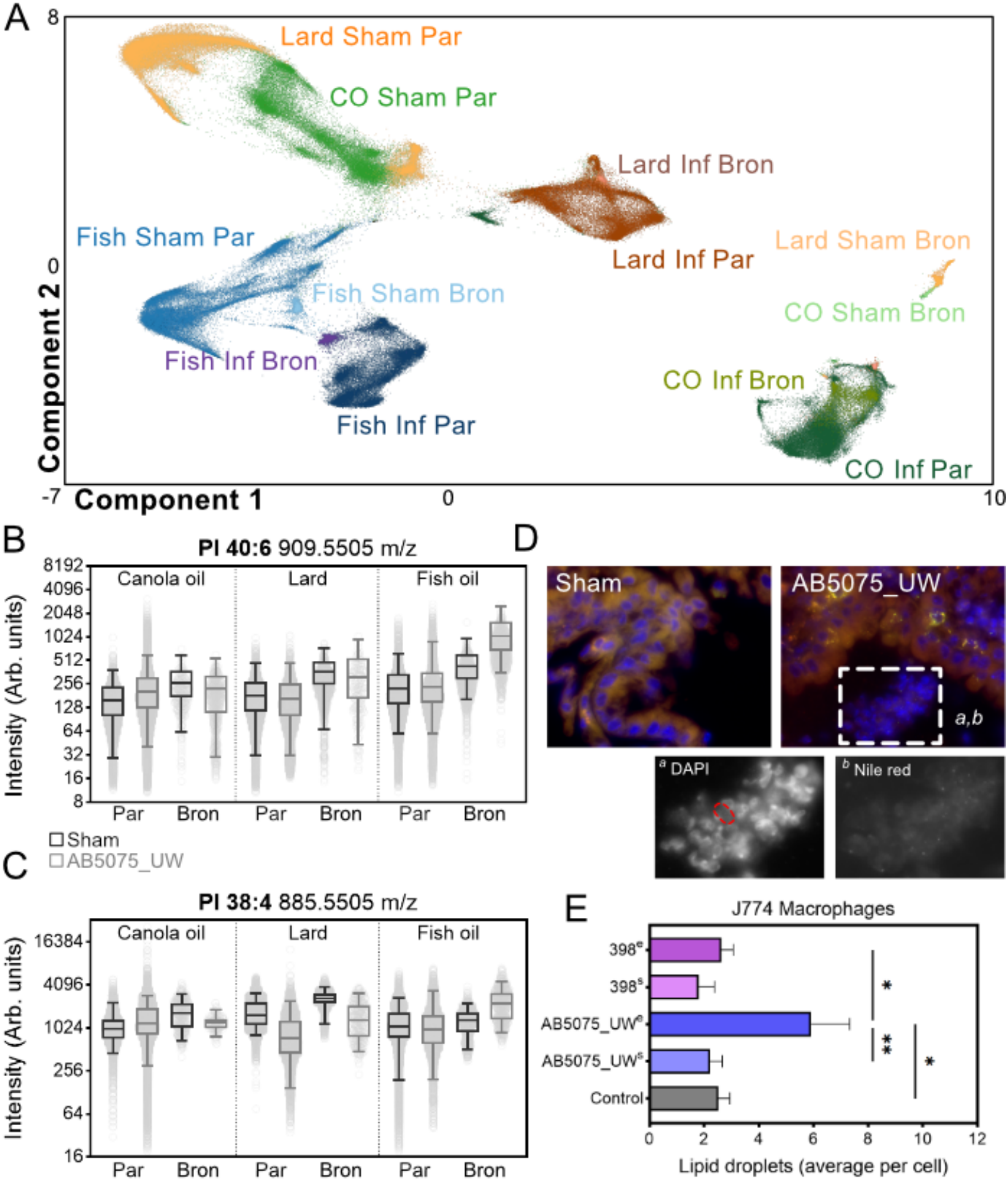
Diet dictates the host lung environment. **(A)** 2D-MALDI data (negative mode) were clustered via UMAP analyses and interrogated for their respective localisation across the parenchyma (Par) or bronchiolar lining (Bron) in mouse lung tissues (*n* = 1). Spatial segmentation was based on hierarchical lipidomic clustering and H&E staining (Figure S2C). Pixels are coloured according to the dietary status of the animal (CO = canola oil, Fish = fish oil), and sham or *A. baumannii* AB5075_UW infection (Inf). **(B-C)** The abundance of **(B)** phosphatidylinositol (PI) 40:6 (909.5505 m/z) and **(C)** PI 38:4 (885.5505 m/z) was quantified as intensity per pixel (arbitrary units), following spatial segmentation (Figure S2C). Each pixel is presented as an open circle, with the box and whiskers plot denoting the 5-95 percentiles. **(D)** Fluorescent microscopy of lung tissue, with a focus on the bronchiolar lining (representative image of >3 biological replicates). The yellow to red colouring indicates the neutral to polar lipid gradients, respectively. The inset (*^a,b^*) denotes possible immune cells in the lumen of the bronchioles with the subsequent presentation of the separated signals for nuclei (*^a^* DAPI, red dotted circle indicates possible intracellular *A. baumannii*) and neutral lipids (*^b^*Nile red). **(E)** Enumeration of the average number of lipid droplets in J774 macrophages, without bacterial cells (control) or cultured with strains AB5075_UW or 398 in the stationary (*^s^*) or exponential (*^e^*) phase. Data represent cells from 6 biological replicate analyses for the control and AB5075_UW samples, 5 for 398*^e^* and 4 for 398*^s^*. One-way ANOVA Tukey’s post hoc test. * = p< 0.05, ** = p < 0.01.

The interrogation of pulmonary lipids at higher resolution via Nile red staining and microscopy revealed the presence of lipid droplets in the bronchiolar epithelial cells of fish oil-fed animals, but only following infection (Figure 2D). We also identified lipid droplets in putative immune cells in the lumen of the airways, alongside predicted intracellular *A. baumannii* cells (Figure 2B*_a,b_*). Raman spectroscopy and principal component (PC)-based mapping supported the identification of lipids in the cell lining the bronchioles (PC4 and 1436 and 1662 cm^-1^), as well as the presence of two distinct immune cells (PC2 and PC4)^31^ (Figure S2D). We then sought to study the relationship between macrophages, lipid droplets and *A. baumannii* in greater detail. Cell culture analyses found that actively growing log-phase *A. baumannii* AB5075_UW cells triggered the formation of lipid droplets in macrophages (Figure 2E). In contrast, stationary phase AB5075_UW cells, or *A. baumannii* strain 398, which has enhanced intra-macrophage growth capabilities compared to strain AB5075_UW, did not support this. In light of the differences observed in the lipid shifts and *A. baumannii* infection burden between dietary groups, the expression of key inflammatory markers was studied. As an indicator of immune stimulation, *Tnfa* was indeed significantly upregulated following infection in the canola oil and lard groups (Figure S2D). A smaller, and non-significant change was observed for mice fed the fish oil diet. Although no changes were observed in the expression of *Cox2* in any of the dietary groups (Figure S2E), the possible dampened immune response may be related to the anti-inflammatory roles of ω-3 PUFA.

Collectively, these findings indicate that infection remodels the pulmonary lipid landscape predominantly through spatial redistribution rather than large-scale changes in lipid abundance. The localisation of PUFA-containing lipids and lipid droplets within bronchiolar structures suggests that pulmonary lipid responses to infection are highly compartmentalised, cell specific and that diet directly affects these lipid fluxes.

### Dietary intervention reprograms the liver’s metabolic and immune response to infection

Given that infection-induced lipid remodelling is initiated through mobilisation of adipose reserves and coordinated through hepatic processing, we next examined the impact of diet on liver lipid homeostasis. Unlike our observations of circulating lipids, the lard diet did not lead to retention of total hepatic lipids compared with the low fat or fish oil diets (Figure 3A). Mice on the fish oil diet saw a redistribution in storage associated lipid classes (Figure S3A&B). The relative abundances of triacylglycerols (TAGs) and cholesteryl esters, the first and second most predominant liver storage lipids, shifted in favour of TAGs. The distribution of fatty acid species in the lipid storage compartment of the liver, the hepatic lipid droplets, also saw a dramatic shift in the fish oil diet group (Figure S3C). A difference was seen in ω-3 PUFAs (EPA and DHA) between the low fat and high lard diet groups (both approx. 3%) and the fish oil diet group (approx. 44%), at the expense primarily of monounsaturated C18 fatty acids. This suggests that the liver dampens *de novo* synthesis of unsaturated fatty acids, during the mass storage of ω-3 PUFAs, which was indeed observed during transcriptional profiling of liver tissues (Figure S3D).

**Figure 3:**
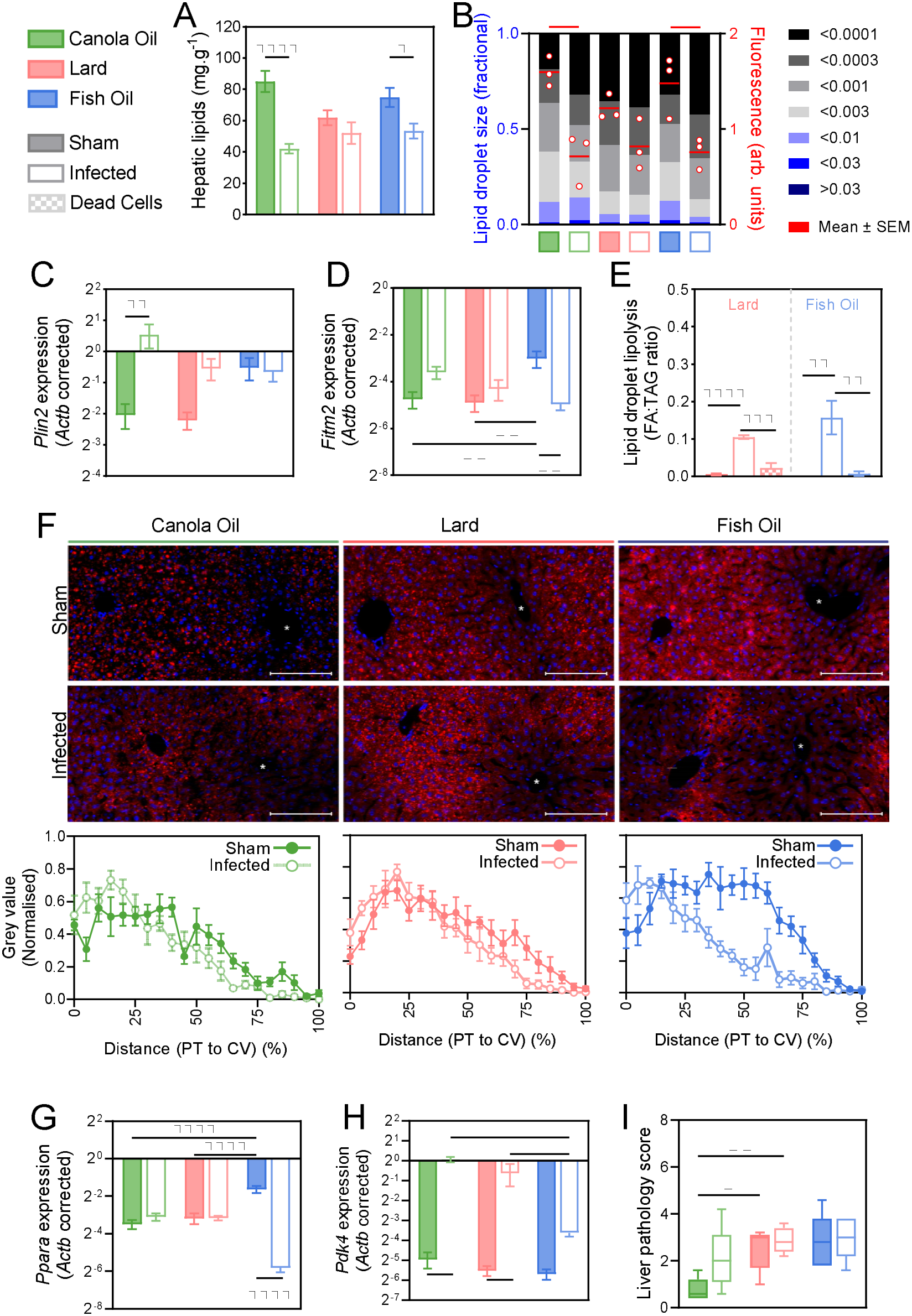
Dietary intervention reprogrammes the liver’s metabolic response to *A. baumannii* AB5075_UW infection. (**A**) The total liver lipid load was quantified on silica plates and pixel densitometry (*n* = 4). **(B)** The average fluorescence intensity of isolated lipid droplets (LDs) were determined by ImageJ analysis of fluorescence microscopic images after Nile red staining. The relative abundance (fraction of total; left y axis) of LD size ranges are shaded blue to black (*n* = 3), where the smallest detectable LD equalling 500 nm. The mean fluorescence intensity (arbitrary units; right y axis) is given in red. **(C)** Transcriptional analysis of liver tissue *plin2* expression relative to *actb* (*n* = 4). **(D)** Transcriptional analysis of liver tissue *fitm2* expression relative to *actb* (*n* = 4). **(E)** Free fatty acid (FA) and triacylglycerol (TAG) ratios of hepatic lipid droplets isolated from infected animals subjected to the lard of fish oil diet were determined following *ex vivo* exposure to live or dead (formaldehyde fixed) *A. baumannii* AB5075_UW cells for 4.5 hours (*n* = 4). **(F)** Fluorescent microscopy overlay at 20× magnification of liver tissue sections of hepatic lobules stained with Nile red (lipids; red) and DAPI (nuclei; blue). Scale bar is 200 µm and asterisks denotes the central vein. The spatial distribution of relative Nile red fluorescence intensity between portal triads (PTs) and central veins (CVs) are displayed as normalised pixel greyscale intensity (grey value) against percent distance along the PT-CV axis length (*n* = 6). **(G)** Transcriptional analysis of liver tissue *ppara* expression relative to *actb* (*n* = 4). **(H)** Transcriptional analysis of liver tissue *pdk4* expression relative to *actb* (*n* = 4). **(I)** Blinded liver sections stained with haematoxylin and eosin were scored for tissue pathology according to established criteria (sham *n* = 5; infected *n* = 7). All panels: data (mean ±SEM) were analysed by one-way ANOVAs with Šidák’s post hoc test, * = p < 0.05, ** p < 0.01, *** = p < 0.001, **** = p < 0.0001.

Following infection, an overall drop in total lipid load in the low fat and fish oil groups was observed, a trend more mildly replicated in mice fed with the high lard diet (Figure 3A). Infection resulted in a mild redistribution of the lipid classes of animals on the fish oil diet, as CEs became more prominent (Figure S3A). The most abundant fatty acid species across the diet groups (palmitic acid [C16:0], oleic acid [C18:1ω-9] and DHA), were affected by infection (Figure S3C). Specifically, the decrease in DHA and concomitant increase in C18:1ω-9 in infected animals on the fish oil diet is consistent with the upregulation of fatty acid synthesis (*Fasn*) and downregulation of uptake (*Cd36*) (Figure S3D). Despite substantial differences in lipid droplet composition between dietary groups, the increase in lipid droplet numbers following infection was relatively consistent, though again not significant in the lard group (Figure S3E). This increase in the number of LDs corresponded with a decrease in the average size of lipid droplets in each diet group, again with nonsignificant replication of this trend in the lard diet group (Figure 3B). Together, these observations indicate that infection caused the activation of lipids stored in lipid droplets through their disintegration and resultant increase in surface area. This is supported by the transcriptional upregulation in *Plin2* seen in the low fat and lard diet groups (Figure 3C), which is activated as a consequence of increased lipid droplet metabolic activity. The less dramatic change in *Plin2* expression observed in the lard diet group is consistent with the less intense changes seen in total lipid load and lipid droplet remodelling for this diet. Conversely, for the fish oil diet group, *Plin2* induction was decoupled from infection-induced activation of lipid droplets, as it was already expressed at elevated levels in the livers of sham mice, possibly due to dramatic overloading with PUFAs. Similarly, the baseline transcriptional expression of *Fitm2*, a gene encoding a protein that drives lipid droplet synthesis, was elevated in mice on fish oil compared to the other diets, but was uniquely repressed following infection (Figure 3D). Importantly, a change in lipid droplets can be influenced by *A. baumannii* bacteria directly. *Ex vivo* hepatic lipid droplets exposed to the pathogen demonstrated lipolysis of TAGs to free fatty acids (Figure 3E). Interestingly, lipid droplet TAG lipolysis was mediated by live, but not dead bacterial cells (fixed), with similar magnitudes observed between lipid droplets from the livers of animals on the lard and fish oil diets. Lipid droplet activation and processing can be spatially resolved along the hepatic sinusoids from the portal triad to central vein. While the low fat and lard diet groups had a consistent peak of lipid droplet packing at 25% distance from the portal triads to the central veins of liver lobules, with and without infection, the fish oil diet group had substantially greater mid-lobular packing of lipid droplets, that was reversed upon infection (Figure 3F).

The levels of *Ppara*, the gene encoding the master lipid homeostasis transcriptional regulator peroxisome proliferator-activated receptor alpha (PPARα), were different among the diet groups (Figure 3G). No transcriptional shifts of *Ppara* were seen following infection in the low-fat and lard enriched diet groups. However, downstream transcriptional shifts consistent with heightened PPARα activity were observed following infection, as differential regulation of canonical PPARα targets was apparent (Figure S3D). A lipid utilisation transcriptional profile consistent with induced PPARα activity was observed, characterised by reduced direction of carbohydrates into the tricarboxylic acid cycle, as evidenced by the upregulation of the pathway’s repressor, *Pdk4* (Figure 3H). Further, downregulation in *Fasn*, involved in synthesis of fatty acids, and upregulation of genes involved in lipid uptake from circulation and oxidative breakdown of fatty acids and triacylglycerols was observed (Figure S3D). In contrast, an inversion of this infection-induced profile was seen in the fish oil group. Here, *Ppara* transcriptional expression was heightened prior to infection compared to the other diet groups but was dramatically decreased following infection (Figure 3G). Collectively, this demonstrates that the lipid homeostasis of animals on the fish oil diet have a vastly distinct baseline, and that this results in bespoke infection responsiveness. To observe the pathological potential of *A. baumannii*, histological scoring of liver sections was undertaken (Figure 3I). Significant stress induced by the fish oil diet, and thus PUFA accumulation, was seen in uninfected livers of this group, compared with the low-fat diet group. Infection did not lead to major pathological exacerbations.

In the low-fat and lard diet groups, significant increases in immune cell presence were observed following infection (Figure 4A). A higher baseline did not increase following infection in the fish oil diet group. Interestingly, the impacts of infection on transcription of proinflammatory cytokine interleukin-6 (*Il-6*) and transcription factor nuclear factor kappa-light-chain-enhancer of activated B-cells (*Nf*κ*b*) were largely conserved across the diet groups (Figure 4B). Despite this, a three-fold decrease in *Tlr4* mRNA following infection was seen, uniquely in the fish oil diet group. This was associated with a shift in immune composition away from populations associated with oxidative and cytotoxic effector functions. The presence of neutrophils revealed minimal change following infection, with a marginally higher number in infected animals fed fish oil compared to canola oil (Figure 4C). However, the Ly6C^hi^ fraction of these neutrophils, an inflammation-biased and recruitment-associated neutrophil population primed for strong oxidative effector activity, drops following infection. This reduction is expected as Ly6C^hi^ cells are remodelled by inflammatory cues, however the magnitude of this decrease is significantly exacerbated in the fish oil group. Further, a weaker induction of macrophages was seen in the fish oil group following infection compared to the other diets, despite comparable or elevated monocyte representation in the former (Figure 4D). In parallel, significant shifts deprioritising the presence of the cytotoxic cellular compartment (natural killer [NK] cells, CD8^+^ T-cells, CD4^+^ NKT-like T-cells) and cells that support inflammatory amplification (conventional CD4^+^ T-cells) were observed in mice fed the fish oil diet (Figure 4E). The reduction in relative B-cell abundance following infection was less dramatic in the fish oil group compared with the other two diet groups, consistent with a less significant skew towards a cytotoxic and innate-like immune profile. Together, these data indicate the liver immune profile of the fish oil diet group is less burdened by oxidative and cytotoxic influence effectors and the dominance of inflammatory-biased neutrophils. This immune restructure is consistent with a shift away from a TLR4-amplifying profile.

**Figure 4:**
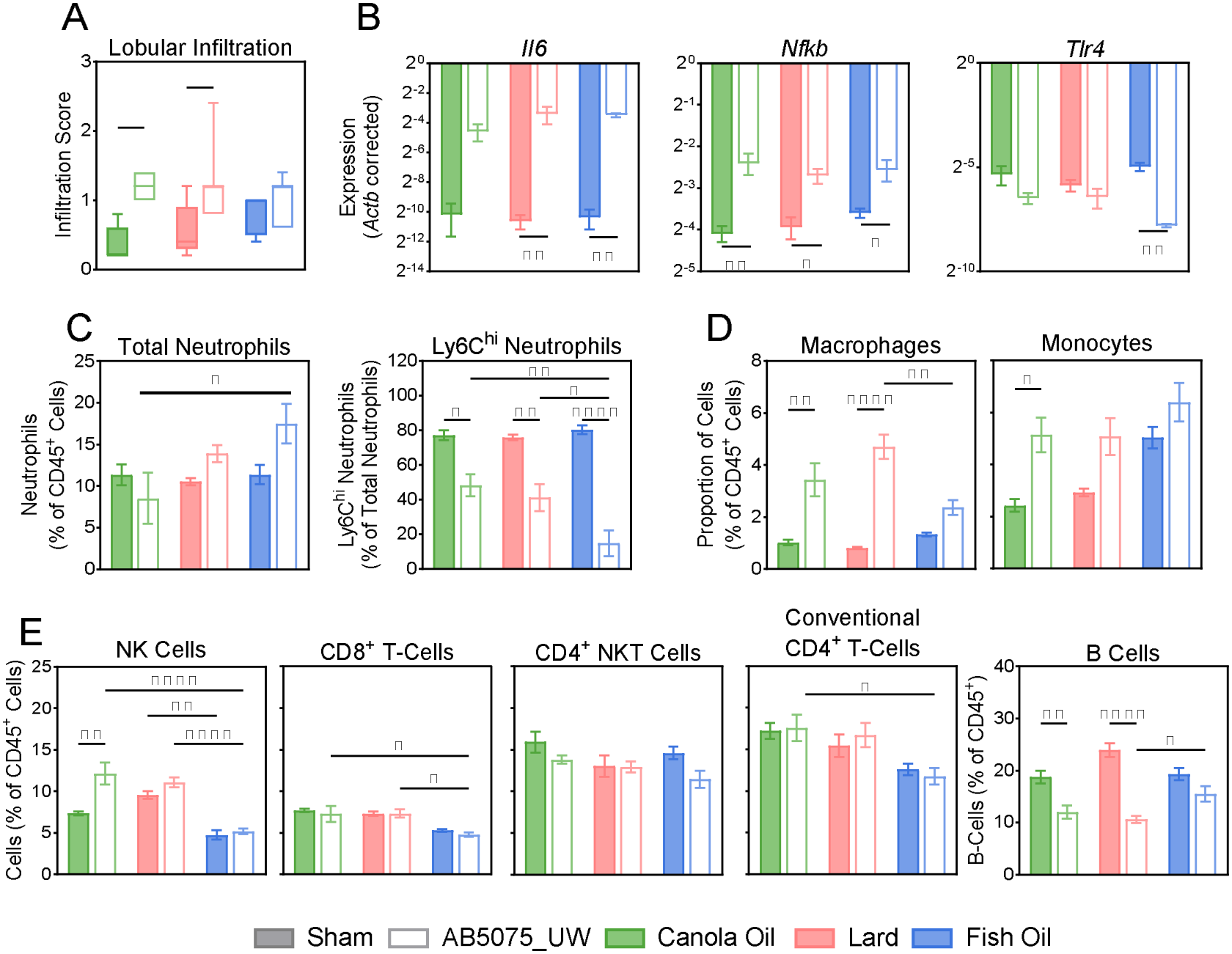
Dietary intervention impacts the liver immune cell profile response to *A. baumannii* AB5075_UW infection independent of cytokine activity. (A) Blinded liver sections were stained with haematoxylin and eosin and scored for lobular immune infiltration (sham *n* = 5; infected *n* = 7). **(B)** Transcriptional analysis of liver tissue *il6*, *nfkb* and *tlr4* expression (*n* = 3). **(C-E**) Flow cytometric analysis (sham *n* = 5; infected *n* = 7) of the relative abundance of **(C)** neutrophils (proportion of total CD45^+^ population, and the Ly6C^hi^ proportion of gated neutrophils), **(D)** monocytes and macrophages and **(E)** lymphoid immune cells. Data were plotted with the mean (± SEM) and analysed by one-way ANOVAs with Šidák’s post hoc test. * = p < 0.05, ** = p < 0.01, **** = p < 0.0001. NK = natural killer and NKT = natural killer like T cells.

### Pathogen identity determines the liver’s lipid metabolic response to infection

Since dietary lipid interventions profoundly altered responses to *A. baumannii*, we next asked whether the associated adipose tissue-hepatic lipid programme represented a conserved response to infection or was pathogen-specific. A direct comparison with standardised dietary intake (5% canola oil enrichment) between two distinct Gram negative pathogens, taxonomically divergent at the level of order (*A. baumannii* AB5075_UW and *K. pneumoniae* SGH10), and a Gram positive pathogen (*S. pneumoniae* D39) was pursued (Figure 5A). When comparing the two Gram-negative pathogens, *K. pneumoniae* consistently colonised mouse niches at higher numbers than *A. baumannii*, especially in the perigonadal adipose tissue where *K. pneumoniae* colonisation was 10,000 fold greater (Figure 5B). This corresponded with a dramatic reduction in the weight of these adipose tissue depots (Figure 5C) only seen in *K. pneumoniae*-infected tissues. Further, mice infected with *K. pneumoniae* sustained twice the magnitude of weight loss (10%) compared to *A. baumannii* (5%) (Figure 5D). *S. pneumoniae* infection exerted minimal impacts on adipose tissue and whole body weight. While all mice presented with signs of disease, clinical scores were highest in *A. baumannii*-infected mice and lowest in *S. pneumoniae*-infected mice (Figure 5E), despite the highest levels of bacterial burden in the blood for the latter. That the disease severity of mice infected with *A. baumannii* was worse than that of mice infected with *K. pneumoniae* was corroborated by the level of liver damage, as assayed by serum concentrations of the liver enzymes alanine aminotransferase and aspartate aminotransferase (Figure 5F). Liver enzyme levels in *S. pneumoniae* infected sera were elevated to an intermediate degree. Lipid responses to infection with the different pathogens were also divergent. Accumulation of liver lipids was highest following *K. pneumoniae* infection (Figure 5G). A marked shift was seen in the accumulation of TAGs, with proportional decreases in cholesteryl esters. *In situ* analysis of lipid droplets via high resolution microscopy supported the *ex vivo* biochemical analyses, as the size of lipid droplets increased most dramatically by *K. pneumoniae* infection, followed by *A. baumannii*, with little difference induced by infection with *S. pneumoniae* (Figure 5H & S5). Lipid storage appeared to be antagonised in livers infected with *A. baumannii* and *S. pneumoniae* through four-fold *Pparg* downregulation, not observed in *K. pneumoniae* infected livers (Figure 5I). This was also underpinned by the downregulation of lipid uptake mediator *Cd36*, seen only following infection with *A. baumannii* or *S. pneumoniae*. *Ppara* was downregulated in all infected mice, but the magnitude of repression was least severe following *K. pneumoniae* infection. Expression of inflammatory factors was also different between pathogens, with *K. pneumoniae* uniquely downregulating *Nfkb* and inducing *Il6* to a lesser degree than the other infections. *S. pneumoniae* induced these markers most strongly, with a significant upregulation of *Nfkb* and *Il6*, compared to infection with either *A. baumannii* or *K. pneumoniae*.

**Figure 5:**
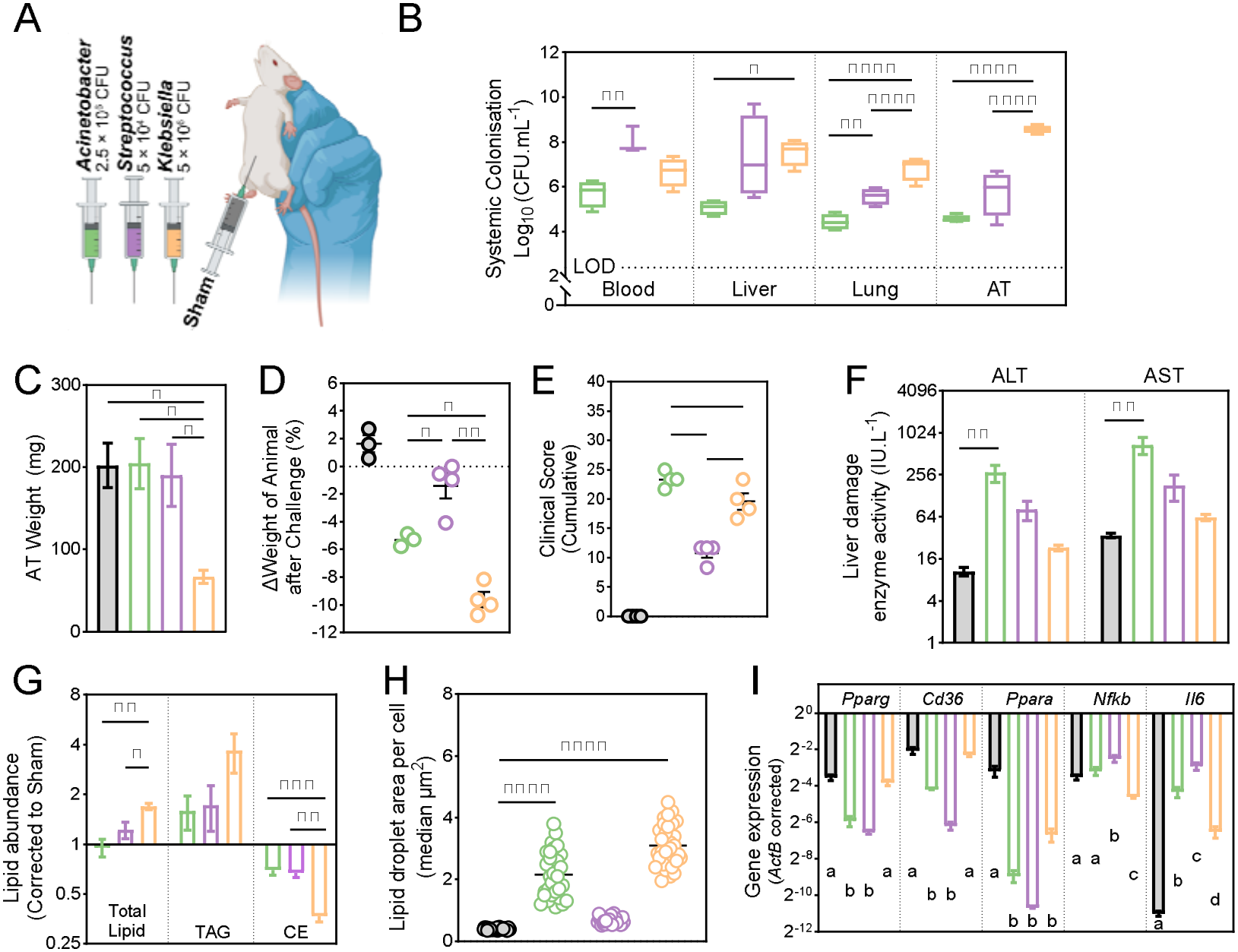
Pathogen identity determines the lipid metabolic response to infection. (**A**) Mice were maintained on a 5% canola oil diet and dissected according to the timeline and strategy outlined in Figure 1A. Mice from all groups were challenged via intraperitoneal injection with one of sham-treatment (phosphate-buffered saline vehicle), *Acinetobacter baumannii* AB5075_UW (3 × 10^5^ CFU.animal^-1^), *Streptococcus pneumoniae* D39 (5 × 10^4^ CFU.animal^-1^) or *Klebsiella pneumoniae* SGH10 (1 × 10^5^ CFU.animal^-1^). (**B**) Post challenge bacterial colonisation across systemic host niches was measured by CFU enumeration (AT = adipose tissue, LOD = limit of detection; *n* = 4). (**C**) Perigonadal adipose tissue depots were weighed (in milligram) post excision (*n* = 4). (**D**) Change in animal weight (in percentage) compared to pre-infection were measured (sham & AB5075_UW *n* = 3, D39 & SGH10 *n* = 4). (**E**) The clinical score was determined based on reluctance to move, hunched posture, ruffled coat, sunken eyes and laboured breathing following infection, immediately prior to euthanasia (sham & AB5075_UW *n* = 3, D39 & SGH10 *n* = 4). (**F**) Liver damage was assayed via measurement of serum concentration of alanine aminotransferase (ALT) and aspartate aminotransferase (AST) (*n* = 4). (**G**) The total liver lipid load was quantified on silica plates and immediate densitometry (*n* = 4). Triacylglycerols (TAGs) and cholesteryl esters (CE) were separated from total lipids via thin layer chromatography. (**H**) Hepatic lipid droplet morphology following bacterial exposure. Individual lipid droplets were segmented from reconstructed 3D Airyscan2 image stacks using LABKIT machine-learning-based pixel classification. Binary segmentation masks were imported into Imaris for 3D object-based quantification of individual lipid droplet morphological parameters, including surface area, size and fluorescence intensity. Approximately 50 cells were sampled per experimental condition across tissue regions encompassing two vascular structures and intervening parenchyma. Representative maximum intensity projections and lipid droplet object masks are shown in Figure S6; quantitative measurements were derived from 3D image stacks. (**I**) Transcriptional analyses of *pparg*, *cd36*, *ppara*, *nfkb* and *Il6.* Data (*Actb*-corrected) are presented as mean (± SEM, sham, AB5075_UW & SGH10 *n* = 4, D39 *n* = 3). **(B-I)** Date were analysed by one-way ANOVAs with Tukey’s post hoc test (C, D, E, H & I) or Šidák’s post hoc test where pairwise comparisons were preselected (B, F & G). * = p < 0.05, ** = p < 0.01, *** = p < 0.001, **** = p < 0.0001.

Together, these findings demonstrate that pathogen identity strongly influences hepatic metabolic responses to infection. Whereas *A. baumannii* and *S. pneumoniae* infection is associated with inflammatory liver injury and suppression of lipid storage pathways, *K. pneumoniae* infection activates lipid storage pathways, likely fed by the supply released from activated adipose tissue.

### Diet plays a differential role in hepatic lipid and inflammatory responses to K. pneumoniae infection

This study has highlighted the differential lipid fluxes between infection with *A. baumannii* and *K. pneumoniae*, and that diet can influence infection outcomes. Hence, we subjected our dietary intervention model (Figure 1A) to intraperitoneal infection with *K. pneumoniae*. Colonisation with *K. pneumoniae* was reduced in the lungs and pleural cavity of mice fed the fish oil diet (Figure 6A), which in this intraperitoneal infection model represent sites of systemic dissemination. Surprisingly, *K. pneumoniae*-infected mice on fish oil presented significantly more severe clinical signs compared to infected animals on the other diets (Figure 6B). This occurred alongside reduced systemic wasting, as both total body weight loss and perigonadal adipose tissue depletion were significantly attenuated in the fish oil fed mice (Figures 6C-D).

**Figure 6:**
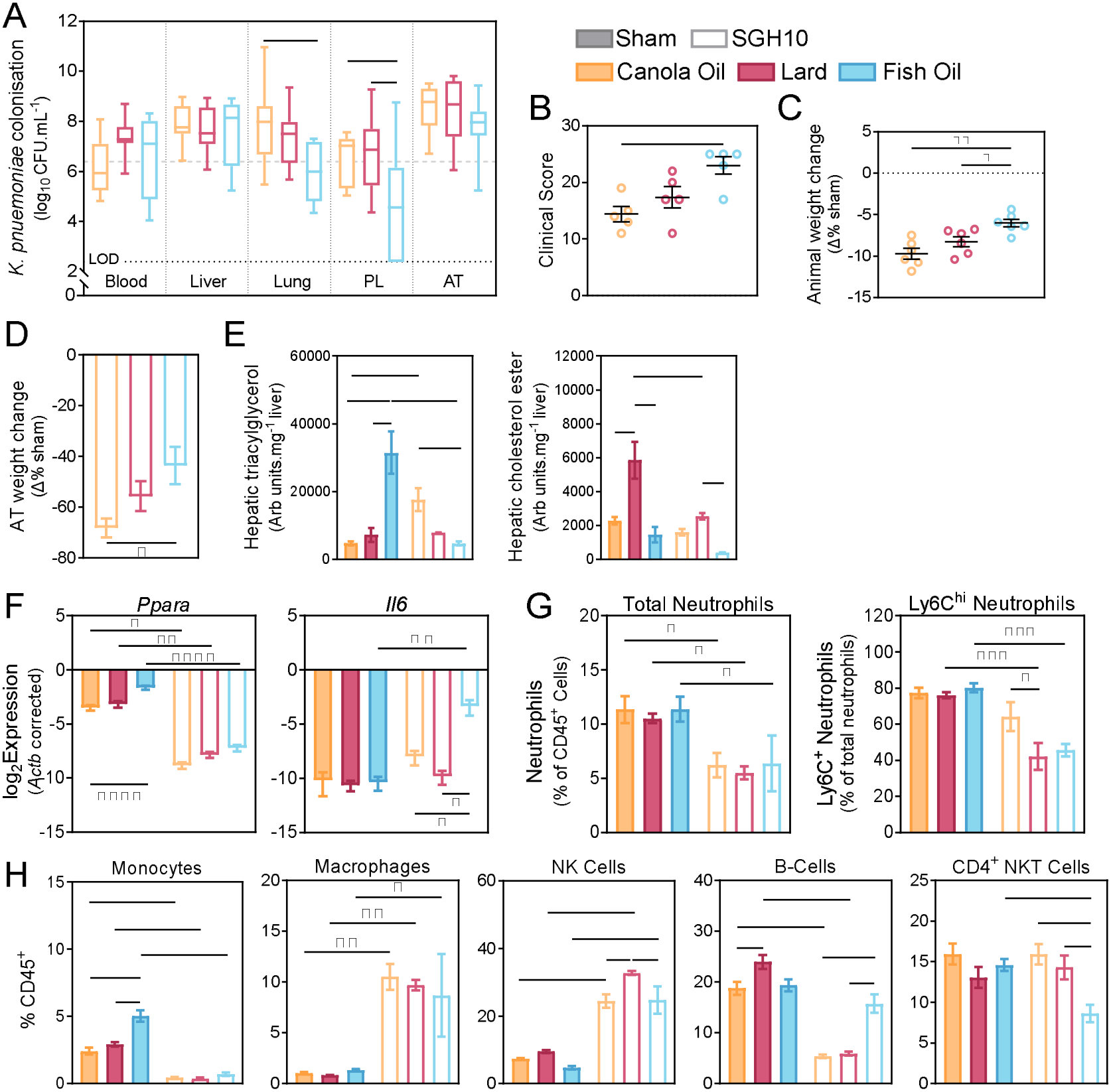
Diet differentially shapes clinical outcomes, hepatic lipid remodelling and inflammatory responses to *K. pneumoniae* SGH10 infection. **(A)** Mice were maintained on a 5% canola oil, 15% lard or 15% fish oil diet and dissected according to the timeline and strategy outlined in Figure 1A. Mice were challenged via intraperitoneal injection with either sham-treatment (PBS vehicle) or *Klebsiella pneumoniae* strain SGH10. Post challenge bacterial colonisation across systemic host niches (PL = pleural lavage, AT = adipose tissue) was measured by CFU enumeration (*n* = 11). **(B)** The clinical score was determined based on reluctance to move, hunched posture, ruffled coat, sunken eyes and laboured breathing following infection, immediately prior to euthanasia. **(C)** Change in animal weight (in percentage) compared to pre-infection were measured. **(D)** Perigonadal adipose tissue depots (AT; *n* = 5) were weighed (in milligram) post excision. **(E)** Thin layer chromatography and densitometry were used to measure the abundance (arbitrary units per milligram of liver) of triacylglycerols (TAGs) and cholesteryl esters (CEs) (*n* = 4). **(F)** Transcriptional analyses of *Ppara* (*n* = 4) and *Il6* (sham *n* = 3, infected *n* = 4) relative to *Actb*. **(G-H)** Flow cytometric analysis of the relative abundance of **(G)** neutrophils (proportion of total CD45^+^ population, and the Ly6C^hi^ proportion of gated neutrophils), **(H)** monocytes, macrophages, natural killer (NK) cells, B cells and natural killer like T (NKT) cells. For flow cytometry data, *n* = 5. **(A-H)** Data were analysed by one-way ANOVAs Tukey’s post hoc test (B, C & D) or Šidák’s post hoc test where pairwise comparisons were preselected (A & E-H). * = *p* < 0.05, ** = *p* < 0.01, *** = *p* < 0.001, **** = *p* < 0.0001.

Interestingly, macroscopic abscess like lesions were frequently observed on the liver surface of the mice fed fish oil following infection, a pattern that was not apparent to the same extent in the other diet groups (Figure S6). Histological analyses of representative lesions indicated these foci were confined to the superficial aspect of the liver, with no evidence of deeper parenchymal abscess formation. Analysis of hepatic storage lipids revealed that infection drove opposing compositional shifts in animals fed canola oil *vs* fish oil diets (Figure 6E). TAG accumulation previously observed with *K. pneumoniae* infection was replicated in the canola diet group. In contrast, no accumulation was observed in the livers of mice on the lard diet, and a dramatic reduction in TAG presence was observed in the fish oil group. Concurrently, cholesteryl ester presence, which was highest in the baseline of the lard group, was reduced following infection in both the lard and fish oil groups, but remained largely stable in animals on the canola oil diet.

Across all diet groups, infection supressed *Ppara* transcriptional expression, although the higher baseline expression observed in fish oil-fed mice was maintained relative to the other diets (Figure 6F). Contrastingly, *Il6* upregulation differed between diets, with the strongest induction seen in the fish oil group. Flow cytometric analysis showed that these transcriptional changes occurred alongside diet-dependent differences in liver immune cell compositions. Total neutrophil abundance reduced similarly across all diet groups following infection. However, the Ly6C^hi^ neutrophil subpopulation was retained stronger in the canola oil group than in the other two diet groups (Figure 6G). Monocyte depletion and macrophage expansion were similar across the diet groups, despite a marginally elevated monocyte baseline in the fish oil group. NK cell expansion was observed in all groups but was significantly greater in lard-fed mice. In contrast, the fish oil group exhibited divergent retention of B cells and reduction in NKT cells following infection compared with the other diet groups. Notably, the heightened *Il6* expression observed in the fish oil group did not correspond to an increased abundance of any specific inflammatory cell population, suggesting that cytokine induction is not directly explained by shifts in immune cell composition.

Collectively, these findings suggest that the fish oil diet group mounted a poorly coordinated metabolic and inflammatory response to infection, characterised by insufficient alignment between adipose tissue lipolysis, hepatic lipid handling and inflammatory signalling.

## Discussion

The liver is the central hub for whole body metabolism, and its homeostatic mechanisms are highly responsive to dietary intake and immune activation. Consequently, the baseline composition of hepatic lipids and the liver’s lipid-processing activity have become important considerations in the context of infectious disease. Our work has demonstrated that dietary lipids can reshape the lipid metabolic trajectory induced by infection.

Direct comparison of infection with distinct pathogens revealed differential engagement of the adipose tissue-liver lipid axis. *K. pneumoniae* was capable of proliferating at vastly higher number in adipose tissue, and the *en masse* release of fat from these reserves, may therefore be directly induced by the pathogen. However, unlike *A. baumannii* and *S. pneumoniae* which can exert lipase activity,^32^ *K. pneumoniae* does not possess a known mechanism for inducing exogenous lipolysis. Therefore, the substantial loss of adipose lipid mass during *K. pneumoniae* infection is likely host mediated. *K. pneumoniae* isolates, including SGH10, can resist the antimicrobial effects of free fatty acids *in vitro*, irrespective of fatty acid chain length or the degree of unsaturation.^33^ Strains *A. baumannii* AB5075_UW and *S. pneumoniae* D39, however, have strong responses to the antimicrobial pressure from exogenous fatty acids, and in particular PUFAs.^25,28,34^ The intense release of free fatty acids in *K. pneumoniae*-infected adipose tissue and the capacity of SGH10 to overcome their potential antimicrobial activity may support the thriving of *K. pneumoniae* in adipose deposits, where *A. baumannii* and *S. pneumoniae* stagnate. The elevated state of lipolysis in the adipose tissue of *K. pneumoniae*-infected animals was likely to contribute to the level of hepatic TAG accumulation, consistent with previous observations.^33^ While a similar trend was seen following *A. baumannii* and *S. pneumoniae* infection, it was to a lesser degree. This was supported by the downregulation of *Pparg* following *A. baumannii* or *S. pneumoniae* infection, but not *K. pneumoniae*, as suppressed PPARγ is consistent with suppressed lipid storage.

Given the susceptibility of PUFAs to oxidative damage, a high flux within a PUFA enriched hepatic environment may confer vulnerability under inflammatory conditions. Following *A. baumannii* infection induced lipid remodelling, the coordinated downregulation of *Ppara* and *Fitm2* suggests a collapse of the dynamic lipid handling programme in the fish oil group. This may reflect a transition away from a metabolically flexible state towards one that limits exposure to oxidative lipid injury. Consistent with this, fish oil fed livers also underwent a distinct immune restructuring following *A. baumannii* infection. These findings suggest the response of the fish oil group may represent a coordinated narrowing of metabolic and inflammatory sources of oxidative stress. However, the marginally reduced bacterial burden in this dietary group when animals were challenged with a high intranasal dose of *A. baumannii*, could also lead to less dramatic immune response.

Strikingly, the fish oil based diet was protective against *A. baumannii* infection but detrimental to *K. pneumoniae* infection. Albeit more profound during *A. baumannii* infection, significant reductions in bacterial burden were observed in some niches of the *K. pneumoniae*-infected mice fed the fish oil diet. Despite this, clinical signs were resolved in the fish oil group infected with *A. baumannii* but, relative to the other diet groups, were exacerbated in the same group infected with *K. pneumoniae*. Following *K. pneumoniae* infection, this fish oil dependent exacerbation of disease severity was associated with a failure to induce the same level of lipolysis in adipose tissue, with a concomitant animal weight loss less prominent compared to infected animals on canola oil or lard diets. This may be in part explained by the diverse hepatic lipid compositions in the different dietary groups. Livers of fish oil fed mice had a higher abundance of baseline TAGs, which diminished dramatically following infection, with opposing TAG fluxes observed in animals on the canola oil diet. Curiously, the lard diet group saw no change in TAG abundance in the *K. pneumoniae* infected livers but instead saw a significantly higher baseline abundance in CEs which reduced to levels comparable to the other diets following infection. This observation is consistent with our work in a paralleled study (DOI). In this model the baseline diet consisted of high fat content (21% ghee), with additional 1.5% cholesterol supplementation, which largely stagnated lipid fluxes in the liver and adipose tissues, and did not induce significant changes in whole animal body weight, either following infection with *A. baumannii* AB5075_UW or *K. pneumoniae* SGH10. This suggests that saturated fats and elevated cholesterol (as seen in the lard diet of this study) result in dampened lipid metabolism consistent with the well-established slow metabolic rate of TAG-associated saturated fats.^35^ By extension, fish oil diets result in lower adipose tissue reserves, and the PUFA accumulation in the form of TAGs appear to be catabolised rapidly, corroborating with their status as “fast fats”. Although the canola oil diet represented a low-fat diet, this more balanced diet supports adequate lipid fluxes to combat the pathogenicity of *K. pneumoniae* infection. This supports the previously established roles for lipids in sequestering endotoxins.^36,37^ Thus, the lipid shortfall as experienced in animals on fish oil diets, upregulation of *Il6*, and the overrepresentation of B cells could underpin this pathology.

In contrast, the protective effect of fish oil during *A. baumannii* infection did not appear to operate through the adipose tissue–liver lipid mobilisation axis. Following intranasal *A. baumannii* infection, in none of the diet groups was adipose tissue lipolysis or significant weight loss induced. This is consistent with the study directly comparing the three pathogens challenged via the intraperitoneal route. This suggests fish oil dependent protection against infection with this pathogen is mediated by another mechanism. In contrast to the *K. pneumoniae* infection model, *A. baumannii* infection reduced the total hepatic lipid load, a result seen in all diet groups. Despite similar trends in lipid load, and lipid droplet size and numbers, transcriptional and tissue morphology studies appear to indicate that the fish oil diet established a distinct baseline lipid programme characterised by greater metabolic flexibility and engagement in lipid handling following infection. This programme may have contributed to the greater adaptive capacity of fish oil fed livers during *A. baumannii* infection.

Alternatively, or additively, the anti-*A. baumannii* activity of PUFA is well established.^27,28,38,39^ These *in vitro* findings were recapitulated in our infection model, as *A. baumannii* cells recovered from the pleural cavity of mice on the fish oil diet exhibited the greatest loss of envelop integrity, followed by *A. baumannii* cells from lard-fed mice, while cells from canola-fed mice showed the least impairment. The enrichment of PUFAs in the bronchiolar lining following *A. baumannii* infection, also reported in response to *P. aeruginosa* infection,^29,30^ was found to be modifiable via dietary supplementation. Considering the susceptibility of *A. baumannii* to PUFAs, this localised enrichment may have contributed to the greater infection resistance in the fish oil group. Interestingly, the magnitude of lipid shifts observed in the pulmonary tissues were again diet dependent, with the canola oil animals demonstrating greater responsiveness compared those fed a lard-enriched diet. being highly responsive. Preliminary observations in the mouse lung and macrophage culture assays indicated roles for lipids in immune cell behaviour, but this requires further study.

The data collected throughout this study challenge a paradigm established by previous research linking septic disease severity with suppression of hepatic *Ppara*. Previous reports have observed that severe sepsis is associated with downregulation of hepatic *Ppara* and the collapse of the adipose tissue liver lipid mobilisation axis.^7,8,40,41^ Following infection with *K. pneumoniae*, animals in the fish oil diet group reached clinical endpoints earlier and more dramatically as compared to those on the other two diets, despite *Ppara* expression being dramatically repressed across all diet groups. In fact, infected livers from the fish oil diet group retained a four-fold higher expression in *Ppara* than those from the other groups. Further, in direct comparison of *K. pneumoniae*, *S. pneumoniae* and *A. baumannii* infection, clinical outcomes did not correlate with *Ppara* repression. Van Wyngene *et al*. proposed a pathophysiological mechanism whereby the circulating free fatty acids liberated from adipose tissue depots enter the liver to be processed for utilisation.^8^ Instead, due to PPARα repression, the lipids accumulate in lipid droplets and contribute to lipotoxicity.^8^ In our intranasal *A. baumannii* infection model, despite heavy systemic bacterial burden and severe clinical presentation, none of the diet groups induced significant accumulation of TAGs and only the fish oil diet group showed the dramatic *Ppara* downregulation. This was also the diet group with the most improved infection outcome. Research on hepatic lipid homeostasis and *Ppara* during infection has largely focussed on Enterobacteriaceae-derived stimuli or polymicrobial models likely enriched for enteric bacteria. Specifically, hepatic *Ppara* suppression has been associated with severe disease following intraperitoneal instillation of live *E. coli*,^7^ *E. coli* sourced lipopolysaccharides (LPS),^42^ autologous faecal slurry^40^ and following caecal ligation puncture.^8^ In line with these studies, intraperitoneal infection with *K. pneumoniae*, another member of Enterobacteriaceae, also induced this phenotype. It is possible the type of innate immune stimulus associated with challenge contributes to these changes; Enterobacteriaceae possess LPS containing outer membranes, whereas *A. baumannii* produces lipooligosaccharide and as a Gram-positive organism, *S. pneumoniae* do not produce these endotoxins.

The results of this study have implications for lipid modulation therapies as adjunctive approaches to treatment of infectious disease. The high ω-3 PUFA dietary intervention used here, provides an example of how dietary lipid modulation can influence infection outcomes. However, the fish oil diet induced opposing effects for the two pathogens investigated, indicating that lipid modulation is not ubiquitously protective or detrimental. Interestingly, the opposing roles for lipid modulation via fish oil enrichments were recapitulated in our parallel study with high fat, high cholesterol diet, in which we studied the impacts of statins (DOI). Statins are cholesterol lowering drugs with pleiotropic effects on inflammation, endothelial function and immune signalling and have been the subject of study for their potential to improve infection outcomes, particularly in sepsis. Statins were found to have detrimental effects during infection with *K. pneumoniae*, with cholesterol processing being the primary associated lipid factor, but had no discernible impact on infection with *A. baumannii*. The pathogen- and diet-dependent responses observed across our studies, and previous work by Karlsson *et al.*, ^43^ may help explain why broad lipid modifying approaches have not translated uniformly across heterogenous clinical sepsis populations.

In addition to establishing distinct baselines, distinct dietary fatty acids also control lipid remodelling during infection. Hence, our findings highlight the importance of considering both host metabolic status and pathogen identity when evaluating the effects of dietary lipids on infection outcomes. Rather than adopting a universal approach to lipid modulation during infection, these findings support the development of targeted, personalised interventions that account for the metabolic phenotype of the host and the identity of the infecting pathogen.

## Resource availability

All lipidomics (LC-MS), MALDI mass spectrometry imaging, fatty acid profiling (GC-MS), microbiological, animal infection and quantitative RT-PCR data supporting the findings of this study are provided in the Article and Supplementary Information. Additional raw data are available from the corresponding author upon request.

## Acknowledgements

BAE’s contribution to this work is supported by NHMRC Ideas Grant 2037191 and the Flinders Foundation.

## Author contributions

Conceptualisation: BAE, JKW, BDJ and CT.

Methodology: JKW, BJD, PT, AF, SM.

Formal analysis: BJD, JKW, SJB, LY, SF, SM, PT, BAE.

Investigation: BJD, JKW, SJB, EH, LY, MJM, SF, MRS, MZ, SM, SA, AF, PT, CT, BAE.

Resources: BAE, CT, DJL, VB, MFF, MS, SM.

Writing – original draft: BJD, BAE, JKW.

Writing – review & editing: BJD, JKW, MJM, SJB, EH, LY, SF, MZ, SM, SA, CT.

## Declaration of generative AI and AI-assisted technologies in the writing process

During the preparation of this work, the authors did not use generative AI or AI-assisted technologies in the writing process. The authors take full responsibility for the content of this publication.

## Supplemental information

Document S1. Supplementary material: Tables S1 & S2 and Figures S1–S6.

## Materials and Methods

### Murine infection and sample processing

Animal experiments were approved by Flinders University Animal Ethics Committee (approval numbers AEC BIOMED1804-8, AEC BIOMED7589-4 and AEC BIOMED7784-3). BALB/c mice (4-weeks old) underwent 4 weeks of dietary intervention on a canola oil-based diet (5% lipids, diet code: SF21-177), a lard-based diet (15% lipids, diet code: SF21-178), or a fish oil-based diet (15% lipids, diet code: SF21-179) (Specialty Feeds, Australia), prior to challenge. To administer an intranasal inoculum, mice were anaesthetised with ketamine (100 µg. g^-1^ bodyweight) and xylazine (10 µg. g^-1^ bodyweight) via intraperitoneal injection. Following anaesthesia, mice were subject to intranasal challenge with 50 µL containing 2 × 10^8^ or 2 × 10^6^ CFU of wild-type *A. baumannii* AB5075_UW, or an equivalent volume of phosphate buffered saline (PBS) vehicle control. Intraperitoneal challenge proceeded without anaesthesia. Mice were subject to intraperitoneal challenge with 200 µL containing 5 × 10^5^ CFU of wild-type *K. pneumoniae* SGH10. For analyses directly comparing infection with AB5075_UW, SGH10 and *Streptococcus pneumoniae* D39, mice were maintained on the 4-week canola oil based dietary intervention prior to intraperitoneal challenge with 2.5 × 10^6^, 5 × 10^5^ and 5 × 10^4^ CFU.animal^-1^, respectively. Challenge doses were retrospectively confirmed by serial dilutions and spot plating onto LB or Todd-Hewitt agar. 18 hours post-challenge, mice were euthanised via CO_2_ asphyxiation. The pleural cavity and bronchioles were lavaged with 1 mL of PBS. Blood was subsequently removed via the vena cava and placed into heparinised tubes. The liver, lungs, nose, and adipose tissue were excised and placed into homogenisation tubes with 1 mL PBS and 2.8 mm ceramic beads, prior to their homogenisation (Precellys Homogeniser). Samples were serially diluted, and spot plated onto LB agar. Plates were incubated overnight at room temperature, and CFUs were enumerated the following day. Sections of liver tissue were excised and placed into RNA-later Storage Reagent (ThermoFisher Scientific) and stored at −80°C prior to their homogenisation (as described above) for the analysis of murine gene expression. For histological analyses, lung and liver tissues were excised from mice and placed into formaldehyde (4% w/v in PBS, pH 7.0). Tissues were fixed for 48-hours (4°C) and subsequently washed with PBS and twice with 30% sterile sucrose over 6 hours prior to a final 48-hour dehydration in 30% sterile sucrose. Samples were then placed in cryomolds (Tissue-Tek, 10 mm × 10 mm × 5 mm). Tissue-Tek OCT compound was placed on top of tissues before snap-freezing in liquid nitrogen-cooled isopentane. Tissues were sectioned to 10 µm in depth (Leica Cryostat 1520) and placed on Indium Tin Oxide coated glass slides (Bruker) or on polyethylenimine-coated microscopy slides prior to use in MALDI-MSI or fluorescent microscopy, respectively.

### Lipid droplet extraction and ex vivo bacterial co-incubation

Approximately 75 mg of liver was excised and cut into small pieces. Lipid droplets were then extracted from the liver tissue using the ab242290 Lipid Droplet Isolation Kit (Abcam), as per the manufacturer’s instructions. Extracted hepatic lipid droplets were stained with Nile red (10 µg.mL^-1^) for 30 minutes, and visualised by fluorescent microscopy under 40× magnification (Olympus BX53). The average fluorescence intensity of individual lipid droplets (arbitrary units) and size were determined using ImageJ/Fiji.

For co-culture with *A. baumannii*, cells from overnight cultures in LB media were collected via centrifugation and resuspended in Dulbecco’s Modified Eagle’s Medium (DMEM; Glucose, L-glutamine, sodium pyruvate and sodium bicarbonate free) to a concentration OD_600_ = 12.75. Bacterial cells undergoing fixation were fixed in 4% formaldehyde solution for 20 minutes at room temperature. Post fixation, cells were washed three times in PBS.

Lipid droplet samples were retrieved from −80°C storage and thawed at 4°C for 60 minutes. Lipid droplets derived from a total of 12 mg of hepatic tissue were transferred into DMEM and suspended with either fixed or live AB5075_UW cells OD_600_ = 3.82 or with a DMEM-only control. Samples were co-incubated under static conditions at 37°C for 4.5 hours for subsequent lipid extraction and thin layer chromatography.

### A. baumannii cell permeability analyses

Aliquots of 30 µL of pleural lavage were incubated in equal volume 10 µM SYTOX Green for 5 minutes. Following 10-fold dilution in filter sterilised PBS, the samples were then analysed on an Attune NxT Flow Cytometer at a flow rate of 25 mL.min^-1^. Bacterial cells were enumerated using forward and side scatter plots, produced using photomultiplier tube voltages of 300 mV and 440 mV, respectively. Accumulation of SYTOX Green was then studied using the BL1 channel (excitation and emission maxima of 488 nm and 530 nm ±30, respectively; photomultiplier tube voltage of 400 mV). Bacterial cell permeability was ascertained using the mean of fluorescence.

### Lipoprotein analysis

For the analysis of circulating lipoprotein levels, blood was removed from the vena cava of mice. Blood was allowed to coagulate for approximately 60 minutes followed by centrifugation (300 × RCF, 10 minutes) for the pelleting of eukaryotic cells and separation of serum. Serum samples were then subject to an additional centrifugation step (12,000 × RCF, 5 minutes) to pellet any bacteria present. Lipoprotein (HDL, LDL/VLDL) content in serum was determined using the AF HDL and LDL/VLDL Assay Kit as per the manufacturer’s instructions (MAK331, Sigma-Aldrich).

### Liver function studies

Blinded images of scanned liver sections (1 lobe per liver, 5 livers per group) stained with haematoxylin and eosin were scored for pathology according to a protocol described previously.^44^ In particular, necrosis was identified by nuclei undergoing pyknosis or karyorrhexis within hyper-eosinophilic regions of poor sinusoidal definition. Inflammatory immune infiltrate and necrosis were judged relative to training uninfected control images.

Alanine amino transferase (ALT) and Aspartate amino transferase (AST) were measured in thawed serum using Liquid ALT or AST Kits (Pointe Scientific, MI, USA). Briefly, 5 microlitres of serum was diluted 1:4 in PBS and plated into black-walled, clear-bottom 96-well plates (Corning) at room temperature. ALT/AST reagents were combined at a 1:5 ratio, heated to 37°C and then 200 μL added to diluted samples. Absorbance measurements at 340 nm were then recorded 1 and 3 minutes following reagent/sample mixing, using a Synergy™ HTX Multi-Mode Plate Reader, set at 37°C, to generate a delta absorbance change over 2 minutes. ALT/AST concentration were then calculated at IU/ml serum from this delta value, using calculation provided by manufacturer. PBS was used as a blank control to determine background absorbance.

### Immune cell analyses

Flow Cytometry

Liver section of ∼100 mg were passed through a 70 µM cell strainer (Corning, NY, USA), washed with RPMI 1640 with 1% FBS solution and centrifuged at 350 × g for 5 minutes. Leukocytes were isolated via a single layer 37.5% isotonic Percoll density gradient (GE healthcare, IL, USA) that was centrifuged for 690 g for 12 mins. Supernatant was removed and cells were then resuspended in red blood cell lysis buffer (PharmLyse, Becton Dickenson, NJ, USA) for 2 minutes at room temperature and then washed twice in FACS buffer (PBS, 0.1% Bovine Serum Albumin (BSA, AusGeneX, QLD, AUS), 2 µM EDTA (Gibco)). Cells were plated into a 96-u-bottom plate and centrifuged at 350 × g for 5 minutes at 4°C. Cells were then incubated with Fixable viability dye 700 (FVB700; BD Biosciences) and FC-block solution (Cytek biosciences) in PBS at room temperature for 10 minutes. FACS buffer was then added and cells centrifuged and stained with the indicated antibodies (Table S1) on ice for 30 minutes. Cells were then washed with FACS buffer and incubated with 4% paraformaldehyde for 30 minutes on ice. Cells were then washed and resuspended with FACS buffer and stored at 4°C, before being run on a FACS Symphony Flow cytometer (BD Biosciences). Flow cytometry data was analysed using FlowJo software (Tree Star, Ashland, USA).

### Nile red staining in J774A.1 macrophages

*A. baumannii* macrophage infections were performed as previously described.^45^ J774A.1 murine macrophage cells (ATCC TIB-67) were seeded at 1.3 × 10^5^ cells per well onto autoclaved glass coverslips in 24-well plates and incubated for 16 to 18 hours in DMEM high glucose (Sigma-Aldrich) supplemented with 10% heat-inactivated fetal bovine serum (hi-FBS; Corning) at 37°C and 5% CO . *A. baumannii* strains AB5075_UW or Ab398 were grown overnight in fresh LB to obtain stationary phase cultures. For exponential phase samples, overnight cultures were subcultured into fresh LB and grown to mid-exponential phase (OD_600_ ≈ 1). Stationary and exponential phase bacteria were pelleted for 5 minutes at 6,500 rpm, washed twice with PBS, and normalized to OD_600_ = 1. Appropriate volumes were added to 1 mL DMEM high glucose with 10% hi-FBS per well to achieve a multiplicity of infection (MOI) of 10. Infected cells were centrifuged for 10 min at 200 × g and incubated at 37°C and 5% CO . At 1 hour post-infection (hpi), macrophages were washed three times with PBS and treated with DMEM supplemented with 10% hi-FBS and 50 μg.mL^-1^ colistin to eliminate extracellular bacteria. At 6 hpi, cells were washed three times with PBS, fixed with 4% paraformaldehyde for 15 min at 37°C, and stored in PBS at 4°C until processing. Glass coverslips were incubated with Nile Red (10 μg.mL^-1^, diluted from a 4 mg.mL^-1^ stock in DMSO) for 30 min at room temperature. Cells were washed three times with PBS and then incubated with DAPI for 30 min at 37°C. Samples were washed with PBS, rinsed with Milli-Q water, and mounted on glass slides using Invitrogen ProLong Gold Antifade Mountant (P36930). Stained samples were analysed by confocal microscopy on a Zeiss LSM880 laser scanning confocal microscope (Carl Zeiss Inc.) equipped with 405 nm diode, 488 nm Argon, 543 nm HeNe, and 633 nm HeNe lasers. Images were acquired with a Plan Apochromat 63x (NA 1.4) DIC objective and ZEN black 2.1 SP3 software and analyzed using ImageJ.

### Lipid Extraction

The lipids from biological samples were extracted by the addition of 1 ml of a chloroform to methanol solution (2:1; v/v). This was followed by vortexing for 2 minutes prior to incubation at room temperature for 10 minutes. 200 μL of 1.5% NaCl was then added, and the suspension vortexed for a further 1 minute, followed by centrifugation at 6,000 × RCF to allow for phase-separation. The lower organic phase was recovered and concentrated via nitrogen evaporation. Samples were stored at −20°C prior to subsequent analysis.

### Total Lipid Quantitation

Following lipid extraction, samples were resuspended in 50 µL chloroform and 50 µL of methanol. Samples were then diluted in methanol to produce a 2-fold dilution series, using canola oil as a positive control (10 mg.mL^-1^). 5 µL was spot plated onto TLC silica gel 60 plates (Sigma-Aldrich). TLC plates were then sprayed with copper sulphate (100 mg.mL^-1^ with 8% phosphoric acid) prior to their incubation at 80°C for 5 minutes. Plates were imaged and densitometry of lipid bands was performed using Image Lab v6.1 software (Bio-Rad).

### Thin Layer Chromatography

Lipid extracts were suspended in 2:1 (v/v) chloroform and methanol and 4 µL loaded on silica gel 60 TLC plates (Sigma-Aldrich) and were developed in either a solvent system of hexane, diethyl ether and acetic acid (80:20:0.5, by volume) for the study of nonpolar lipids. Following development, plates were heated to 80°C for 30 seconds, then processed for visualisation spraying with copper sulphate (100 mg.mL^-1^ with 8% phosphoric acid) and incubation at 80°C for 5 minutes. Plates were imaged and densitometry of lipid bands was performed using Image Lab v6.1 software (Bio-Rad).

### Gas chromatography – mass spectrometry

Stored lipid samples were resuspended in 1:1 chloroform and trimethylsulfonium hydroxide (TMSOH) to generate fatty acid methyl esters (FAMEs). Samples were subsequently analysed using an Agilent 7890A GC system with a 30 m Agilent DB-FastFAME column (Agilent Technologies). Mass spectrometry was completed using a coupled Agilent 5975C MSD system (Agilent Technologies). FAME species were differentiated and determined by comparing to the FAME mix c4-24 standard (Sigma Aldrich). Data analysis was completed using the Agilent MassHunter Qualitative Navigator software (Agilent Technologies).

### Liquid chromatography – mass spectrometry

Lipid profiling was performed on an Agilent 1290 Infinity II LC system coupled to an Agilent 6560 quadrupole-time-of-flight mass spectrometer (QToF) (Agilent Technologies, Santa Clara, USA) as per our previous analyses.^33^ Briefly, the dried lipid samples were resuspended in a 1:1 (v/v) methanol and butanol solution. A sample pool containing all lipid species in all samples was created by combining 10 μL of each sample. The sample pool was analysed under auto MS/MS mode for lipid identification while each individual sample was analysed under MS scan mode for quantitative analysis. A 5 μL injection was made onto an Agilent ZORBAX Eclipse Plus C18 RRHD column (2.1 × 100 mm, 1.8 μm). The column was maintained at 45°C with a flow rate of 0.3 mL/min. The mobile phases consisted of 3:5:2 (v/v) acetonitrile/ water/isopropanol with 10 mM ammonium formate (solvent A) and 9:1:90 (v/v) acetonitrile/water/isopropanol with 10 mM ammonium formate (solvent B). The lipid compounds were eluted using the following gradient conditions: 15%−50% B (0−4.4 min), 50%−57% B (4.4−4.5 min), 57%−70% B (4.5−13 min), 70%−93% B (13−13.1 min), 93%−96% B (13.1−16 min), 96%−100% B (16−16.1 min), 100% B (16.1− 17 min), and 100%−15% B (17−17.2 min). After elution, the column was re-equilibrated for 4.8 min in 15% B. The eluted lipid fractions were detected by Agilent QToF using dual jet stream electrospray ionization (ESI) in both positive (+) and negative modes (−). The operational parameters of auto MS/MS mode were set as follows: nebulizer 35 psi; gas temperature 220°C; gas flow rate 10 L.min-1; sheath gas temperature, 300°C; sheath gas flow rate, 10 L/min; capillary voltage, 3000 V; nozzle voltage, 500 V MS range from m/z 100 to 1700; MS/MS range from m/z 100 to 1700; collision energy 25 V. The operational parameters of MS mode were the same as above except no MS/MS parameters were implemented. Lipids were identified according to accurate m/z, retention time, and fragmentation patterns of tandem mass spectra by comparing the lipidomic database in Agilent Lipid Annotator 1.0 software. A customized database was created using Agilent MassHunter Profinder 10.0. Lipid compounds in each sample were found by a targeted molecular feature searching based on the customised database, and peak areas of identified lipid species were integrated from extracted ion chromatograms. Data processing and statistical analysis were completed with Mass Profiler Professional 15.1 software (Agilent Technologies).

### Matrix Assisted Laser Desorption Ionisation – Mass Spectrometry Imaging (MALDI-MSI)

For Matrix Assisted Laser Desorption/Ionisation Mass Spectrometry Imaging (MALDI-MSI), tissues were processed as above. In brief, lung tissue sections (10 µm in depth) were placed onto ITO slides (Bruker). MALDI -MSI was carried out using previously published methods.^46^ Briefly, sections were washed in 150 mM ammonium formate, dried in a vacuum desiccator, prior to matrix sublimation with 2,5-dihydroxybenzoic acid (DHB) and recrystalised at 60°C for 90 seconds. Tissues were imaged on a timsTOF flex mass spectrometer (Bruker) using the negative ion mode, with a m/z 300-1300 range (neg ion). Tissues were imaged with a 10 µm (lung) or 20 µm (liver) raster size. Lipid species were identified using LipidMaps, and UMAP clustering and spatial segregation was performed suing SCiLS™ Lab (Bruker).

### Raman Microscopy

Raman spectra were collected using an alpha300RAS+ Raman microscope (WiTec Ulm Germany) equipped with the 785 nm laser set at 30 mW power and a 100x objective to give a sample spot size of ∼ 540 nm Ø. Raman maps were collected using project 6 plus software (WiTec Ulm Germany) over a typical sample area ∼88 × 90 µm with a step size of 0.5 µm between points and an integration time of 1 second per point. The resulting map data cube underwent a cosmic ray removal correction (filter size = 2, dynamic factor = 8) and a shape background correction (size = 150). The resulting images were cropped to exclude emissive regions of the sample before PCA analysis. The spectral maps were imported into Orange data mining with the spectroscopy plug-in. The two maps were spectrally and then pre-processed via cutting to the spectral windows 500 to 1800 and 2500 to 3100 cm^-1^ followed by standard normal variate (SNV) scatter and scale correction. The pre-processed spectra the underwent PCA and the first 9 PC’s were used to generate false colour image maps in Origin software and subsequently applied to interrogate lipids and immune cells as per previous works.^31^

### Fluorescent microscopy – Liver and lung lipid distribution

Tissue sections (10 µm in depth) from *A. baumannii* infected or sham mice (one of three diets, Figure 1A) were placed onto PEI coated microscopy slides. Samples were stained with Nile Red for 1.5 hours (10 µg.mL^-1^), washed for 10 minutes in PBS and then stained with DAPI (20 minutes). Tissues were visualised at 20× magnification using fluorescent filters (DAPI, Texas Red) on a fluorescent microscope (Olympus AX70). Images were captured in grayscale and exported from cellSens software (Olympus), prior to artificial colouration in Fiji for presentation and further analysis.^47^ To determine lipid staining intensity within a sample, the Nile red image was converted to binary, followed by the application of a line (width = 150 pixels) from the portal triad to central vein. Distribution of lipid staining was then measured using the Plot Profile tool in FIJI.^47^

### Confocal image acquisition and Airyscan 2 reconstruction of hepatic lipid droplets

Fixed, dehydrated and frozen liver tissue sections (10 µm thick) from sham, *A. baumannii*-, *K. pneumoniae*- and *S. pneumoniae*-exposed animals were collected onto polyethylenimine (PEI)-coated microscopy slides and stored frozen until processing. Sections were subsequently thawed and processed for super-resolution confocal imaging using Nile red (5 µg.mL^-1^) for 30 minutes to visualise neutral lipid-rich structures and Hoechst 33342 to counterstain nuclei. Following staining and washing, sections were mounted using ProLong Glass antifade mountant and allowed to cure overnight before imaging.

3D super-resolution confocal imaging was performed using a ZEISS LSM 980 confocal microscope equipped with Airyscan 2 detector. Images were collected using either 20× dry objective and 40× silicone oil immersion objective. Three-dimensional (3D) z-stack images were acquired across the tissue section depth, with z-step intervals selected according to the Nyquist sampling to provide sufficient axial resolution for subsequent volumetric lipid droplet analysis.

Airyscan 2 processing and reconstruction were performed using ZEISS ZEN software to generate spatially resolved images suitable for downstream segmentation and quantitative analysis. Maximum intensity projections (MIPs) were generated from reconstructed z-stacks for representative visualisation of hepatic lipid droplet distributions. All quantitative lipid droplet analyses were performed using the original reconstructed 3D image stacks rather than maximum projections.

### Machine-learning-based lipid droplet segmentation

Lipid droplet segmentation was performed using LABKIT, an interactive machine-learning-based pixel classification tool integrated into Fiji/ImageJ. Representative reconstructed images were manually annotated to identify lipid droplet-associated fluorescence and background regions. These annotations were used to train a pixel classifier to distinguish lipid droplet-associated pixels from surrounding tissue and background fluorescence.

The trained classifier was applied to reconstructed image stacks to generate lipid droplet - associated pixel classification outputs. Classification results were subsequently converted into binary segmentation masks identifying lipid droplet-associated regions throughout the 3D image volumes.

### Three-dimensional lipid droplet quantification and spatial sampling

Generated binary lipid droplet segmentation masks were imported into Imaris for 3D object-based analysis. Segmented lipid droplet objects were analysed to extract morphological and fluorescence-associated parameters, including lipid droplet number, size, shape and fluorescence intensity.

Lipid droplet measurements were obtained at the individual droplet level within multiple cells sampled across each tissue section. Approximately 100 cells were sampled per tissue, with multiple tissue sections analysed per animal. Cellular sampling was spatially distributed across each section to capture variation in hepatic tissue architecture, including regions encompassing two vascular structures and intervening parenchyma. Individual lipid droplets within sampled cells were quantified from reconstructed 3D image stacks.

Measurements were hierarchically structured, with individual lipid droplets nested within cells, tissue sections and animals. The animal was considered the biological experimental unit for downstream statistical analysis.

### Quantitative Reverse Transcription PCR

RNA from mammalian tissues were initially resuspended in TRIzol and underwent homogenisation first with 2.8 mm ceramic beads, then with 45 mg of 106 µm glass beads (ThermoFisher Scientific). Following phase separation with the addition of chloroform, RNA was extracted using the RNeasy Mini Kit (Qiagen) and treated with DNase I (Qiagen) as per the manufacturer’s protocol. qRT-PCR was performed using the GoTaq^®^ 1-step RT-qPCR kit (Promega) coupled with the CFX Opus 96 (BioRad). Mammalian gene expression was corrected to actin-beta (*Actb*). Primer sequences are listed in Table S2.

