## Supplementary materials for "Infection-induced lipid modulation is diet and pathogen specific"

*** Corresponding author:** Bart A. Eijkelkamp. College of Science and Engineering, Flinders University, Adelaide, South Australia, 5042, Australia. Phone: +61 8 8201 7779. Email: bart.eijkelkamp@flinders.edu.au.

### Supplementary tables

**Table S1:** Panel to assess pan immune cells in liver.

| No | Target | Fluorophore | Clone | RRID | Dilution |
|---|---|---|---|---|---|
| 1 | Viability | FVS700 | | AB_2869637 | 1:1000 |
| 2 | FC Block | | 2.4G2 | AB_394656 | 1:200 |
| 3 | CD11b | PE | M1/70 | AB_396680 | 1:800 |
| 4 | CD11c | BUV737 | HL3 | AB_2870123 | 1:400 |
| 5 | MHC Class II | BV711 | M5/114.15.2 | AB_2738191 | 1:1000 |
| 6 | Ly-6C | FITC | AL-21 | AB_394628 | 1:400 |
| 7 | Ly-6G | PE-Cy7 | 1A8 | AB_1727562 | 1:400 |
| 8 | CD19 | PercpCy5.5 | 1D3 | AB_2621887 | 1:150 |
| 9 | CD3 | PE-CFS594 | 145-2C11 | AB_11153307 | 1:400 |
| 10 | CD4 | BV510 | RM4.5 | AB_2738016 | 1:800 |
| 11 | CD8 | BUV395 | 53-6.7 | AB_2732919 | 1:800 |
| 12 | CD45 | APC-Cy7 | 30-F11 | AB_396774 | 1:800 |
| 13 | F4-80 | BV421 | BM8 | AB_10901171 | 1:400 |

**Table S2:** Primers used in this study.

| Gene name | Forward sequence (5’ – 3’) | Reverse sequence (5’ – 3’) |
|---|---|---|
| *actb* | GGCTGTATTCCCCTCCATCG | CCAGTTGGTAACAATGCCATGT |
| *cox2* | TGCACTATGGTTACAAAAGCTGG | TCAGGAAGCTCCTTATTTCCCTT |
| *ppara* | AGAGCCCCATCTGTCCTCTC | ACTGGTAGTCTGCAAAACCAAA |
| *Pparg* | GGAAGACCACTCGCATTCCTT | GTAATCAGCAACCATTGGGTCA |
| *Il6* | CTGCAAGAGACTTCCATCCAG | AGTGGTATAGACAGGTCTGTTGG |
| *nfkb* | ATGGCAGACGATGATCCCTAC | TGTTGACAGTGGTATTTCTGGTG |
| *pdk4* | AGGGAGGTCGAGCTGTTCTC | GGAGTGTTCACTAAGCGGTCA |
| *pnpla2* | ATGTTCCCGAGGGAGACCAA | GAGGCTCCGTAGATGTGAGTG |
| *Tnf-α* | CCTGTAGCCCACGTCGTAG | GGGAGTAGACAAGGTACAACCC |

### Supplementary figures

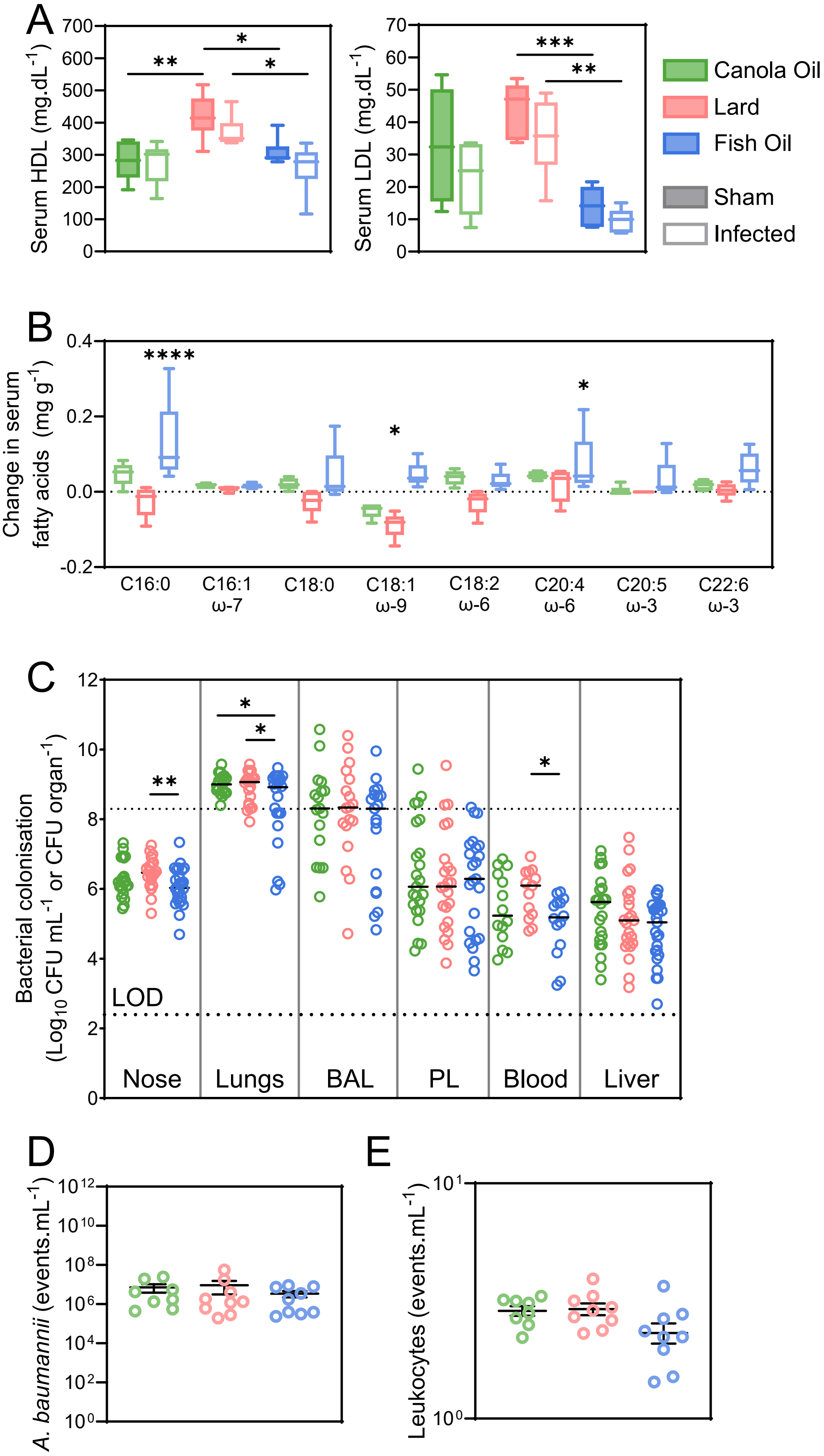



**Figure S1: Core diet model and systemic *A. baumannii* infection data. (A)** The concentration of high-density lipoproteins (HDL) and low-density lipoprotein (LDL) in the blood serum of mice ($n = 6$ for all groups). **(B)** The change in the blood serum fatty acid abundance (quantitated as derived fatty acid methyl esters) following infection ($n = 5$ for all groups). **(C)** Post challenge AB5075_UW colonisation across systemic host niches was measured by colony forming unit (CFU) enumeration following inoculation with $2 \times 10^8$ CFU. Lower dotted line indicates the limit of detection (LOD), the higher dotted line indicates the inoculum concentration. The data represent the mean (SEM) of at least 14 mice, from at least 3 independent experiments. **(D-E)** Populations of **(D)** AB5075_UW and **(E)** unlabelled leukocytes were separated based on forward and side scatter. Data were analysed by one-way ANOVA with Tukey’s post hoc test **(C & D)** or Šidák’s post hoc test where pairwise comparisons were preselected **(A)**, or a one-sample t test **(B)**. $p < 0.05$ *, $p < 0.01$ **, $p < 0.001$ ***.

.

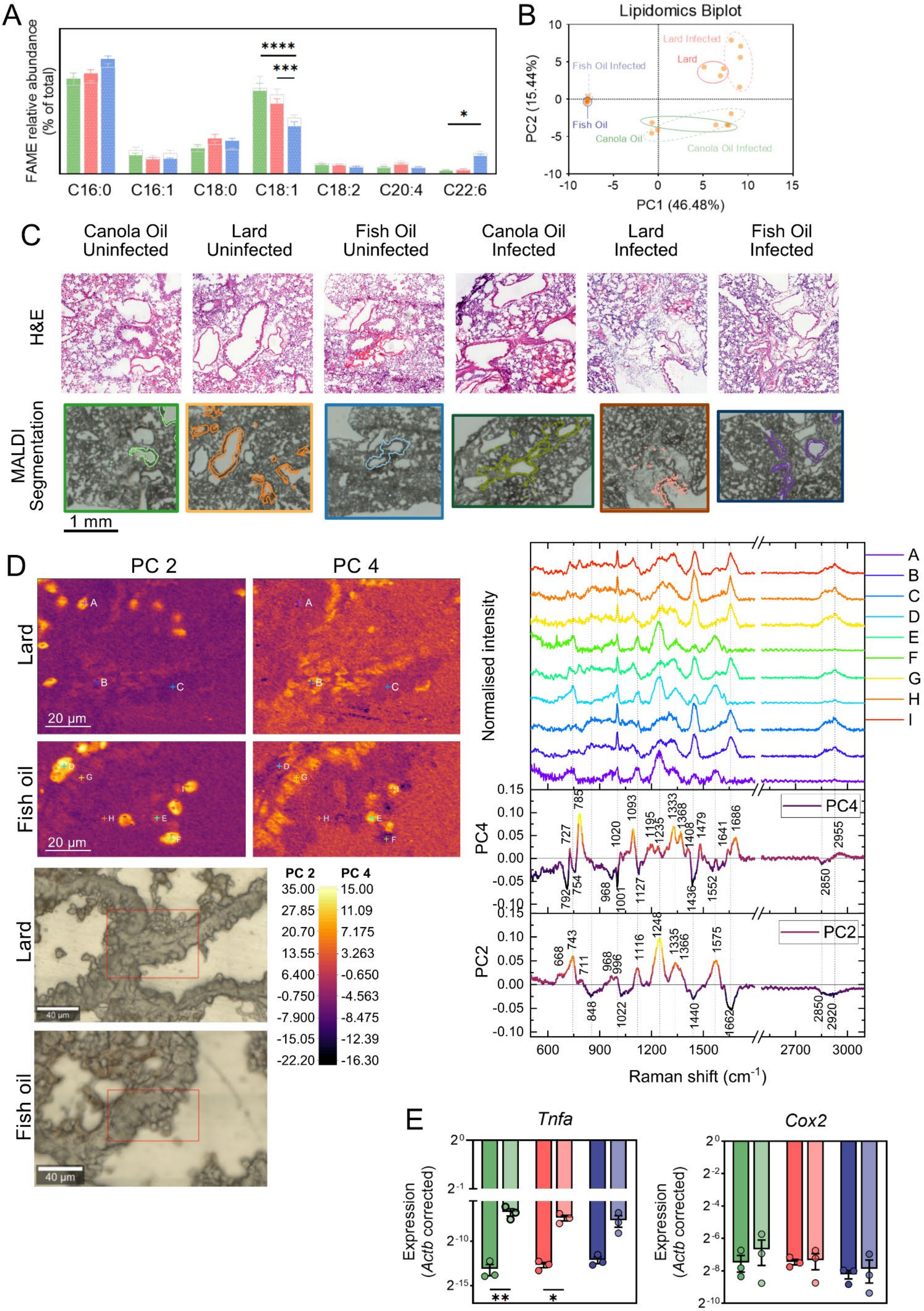

A
FAME relative abundance (% of total)
C16:0
C16:1
C18:0
C18:1
C18:2
C20:4
C22:6
****
***
*
B
Lipidomics Biplot
PC2 (15.44%)
10
5
0
-5
-10
PC1 (46.48%)
-10
-5
0
5
10
15
Lard Infected
Lard
Fish Oil Infected
Fish Oil
Canola Oil
Canola Oil Infected
C
Canola Oil Uninfected
Lard Uninfected
Fish Oil Uninfected
Canola Oil Infected
Lard Infected
Fish Oil Infected
H&E
MALDI Segmentation
1 mm
D
PC 2
PC 4
Lard
A
B
C
20 µm
A
B
C
Fish oil
D
G
I
H
E
F
20 µm
D
G
I
H
E
F
Lard
40 µm
Fish oil
40 µm
PC 2
35.00
27.85
20.70
13.55
6.400
-0.750
-7.900
-15.05
-22.20
PC 4
15.00
11.09
7.175
3.263
-0.650
-4.563
-8.475
-12.39
-16.30
Normalised intensity
A
B
C
D
E
F
G
H
I
PC4
0.15
0.10
0.05
0.00
-0.05
-0.10
PC4
727
785
1020
1093
1195
1235
1333
1368
1408
1479
1641
1686
2955
792
754
968
1001
1127
1436
1552
2850
PC2
0.15
0.10
0.05
0.00
-0.05
-0.10
PC2
668
743
711
968
996
1116
1248
1335
1366
1575
848
1022
1440
1662
2850
2920
600
900
1200
1500
2700
3000
Raman shift ($cm^{-1}$)
E
*Tnfa*
Expression (*Actb* corrected)
$2^{0}$
$2^{-1}$
$2^{-10}$
$2^{-15}$
**
*
*Cox2*
Expression (*Actb* corrected)
$2^{0}$
$2^{-2}$
$2^{-4}$
$2^{-6}$
$2^{-8}$
$2^{-10}$

**Figure S2: The mouse lung environment following *A. baumannii* infection.** **(A)** Fatty acid profiles (GC-MS) of lung tissue prior to and post infection with *A. baumannii* strain AB5075_UW (model as shown in Figure 1A) ($n = 3$). **(B)** Principal component (PC) analysis of LC-MS lipidomic data from lung homogenates as presented in a biplot (infected $n = 4$, sham $n = 3$). **(C)** The tissue morphology as studied following haematoxylin & eosin (H&E) staining (top) and the denoted spatial segmentation of the parenchyma *vs* bronchiolar lining, with the colouring as per Figure 2A ($n = 1$). **(D)** The brightfield images (bottom panels) of AB5075_UW infected mouse lung tissue from animals on a lard or fish oil-enriched diet are shown, with the area targeted by Raman spectroscopy identified by the red box. The PC 2 and 4 analyses of AB5075_UW infected mouse lung tissue from animals on a lard or fish oil-enriched diet are shown spatially (top panels). The Raman spectra of specific areas and possible cells (A-F) are aligned with the PC 2 and 4 spectra, in the panels on the right ($n = 1$). **(D-E)** Gene expression of **(D)** *Tnfa* and **(E)** *Cox2* in the murine lung as determined by qRT-PCR ($n = 3$). **(A & E)** Data are representative of biological triplicates (± SEM). Statistical analyses were performed using a one-way ANOVA with Šidák’s post hoc test; $p < 0.05$ *, $p < 0.01$ **, $p < 0.001$ ***, $p < 0.0001$ ****.

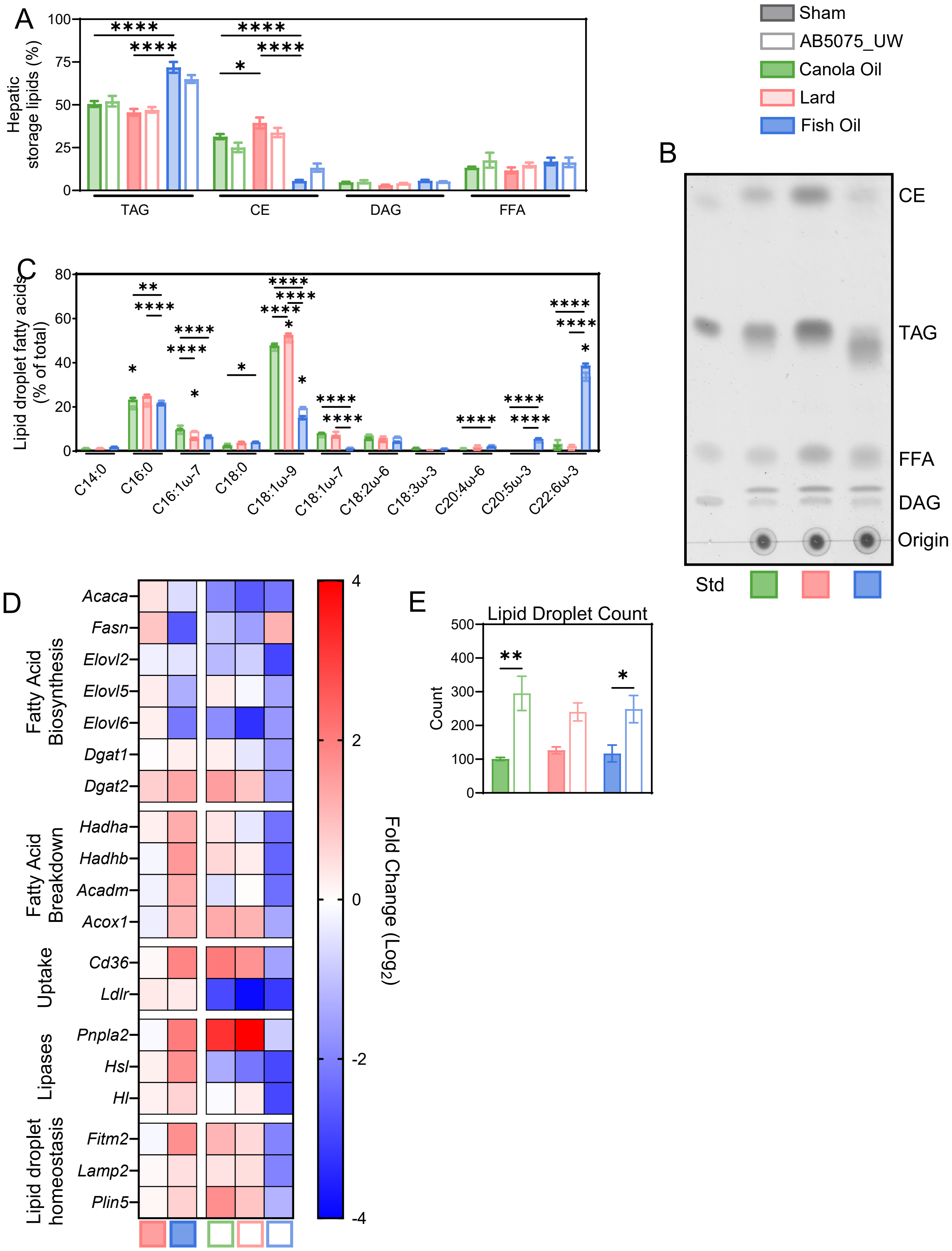



**Figure S3: Lipid and gene expression data of mouse livers following *A. baumannii* infection. (A)** Relative abundance of storage lipids, including triacylglycerols (TAGs), cholesteryl esters (CEs), diacylglycerols (DAGs) and free fatty acids (FFAs), were derived from thin layer chromatography (example provided in **B**) using a solvent system of 80:20:0.5 hexane to diethyl ether to acetic acid, visualised by copper sulphate charring. Data were quantified by densitometry ($n = 4$). **(C)** Relative abundance of fatty acids as a proportion of total fatty acids derived from extracted hepatic lipid droplets was derived by gas chromatography and mass spectrometry ($n = 4$). **(D)** A heatmap of transcriptional targets of PPARα ($n = 4$). The first two columns represent the sham-treated lard diet and fish oil diet (ω-3) groups relative to the sham-treated low-fat canola diet group. The second three columns represent the infected diet groups relative to their sham-treated control groups. **(E)** The total number of lipid droplets extracted from liver tissue. Input standardised by total tissue weight ($n = 3$). **(A, C & E)** Statistical analyses were performed using a one-way ANOVA with Šidák’s post hoc test; $p < 0.05$ *, $p < 0.01$ **, $p < 0.001$ ***, $p < 0.0001$ ****

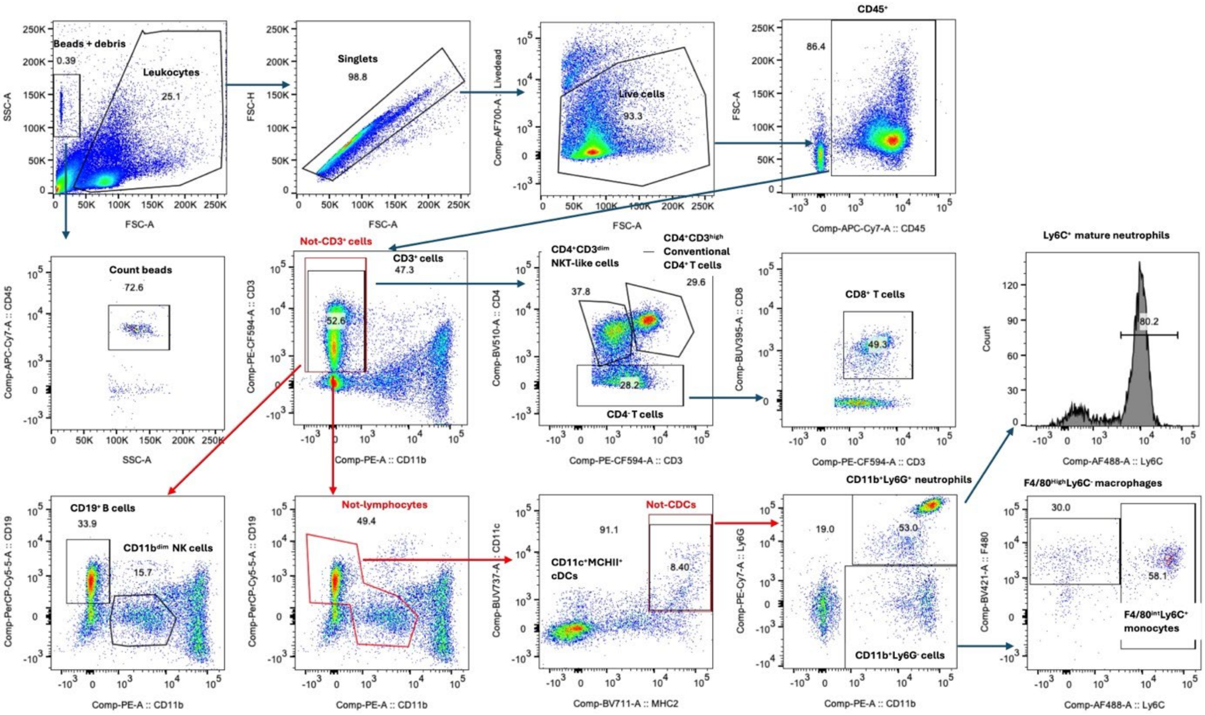


**Figure S4: Gating strategy to identify immune cells of interest in the liver.** Flow count beads were gated on low FSC, and high SSC, and were then further gated on fluorescence into APC-Cy7 detector to eliminate debris. Liver leukocytes were gated based on FSC and SSC properties, that was then further gated on FSC-H and FSC-A to eliminate doublets, FVB700 negative cells to gate live cells and $CD45^+$ cells to identify pan leukocytes. From the $CD45^+$ population, T cells ($CD3^+$) were further gated to identify $CD4^+$ conventional T cells ($CD4^+CD3^{high}$), natural killer T-like cells (NKT-like; $CD4^+CD3^{dim}$) and $CD8^+$ conventional T cells $CD4^-CD3^+CD8^+$). Not-$CD3^+$ cells (cells outside of the red gate) were then gated to identify B cells ($CD19^+$) and natural killer cells (NK cells; $CD3^-CD11b^{dim}$), while a gate to eliminate these populations (Not lymphocytes: cells outside of red gate) was used the then assess myeloid populations. Conventional dendritic cells (cDCs; $CD11c^+MHCII^+$) were identified, and not cDCs (cells outside of red gate) was then used to gate neutrophils ($CD11b^+Ly6G^+$), that was further assessed to identify mature neutrophils ($CD11b^+Ly6G^+Ly6C^+$). $CD11b^+Ly6G^-$ cells were then separated into macrophage ($F4/80^{high}Ly6C^-$) and monocyte ($F4/80^{int}Ly6C^+$) populations.

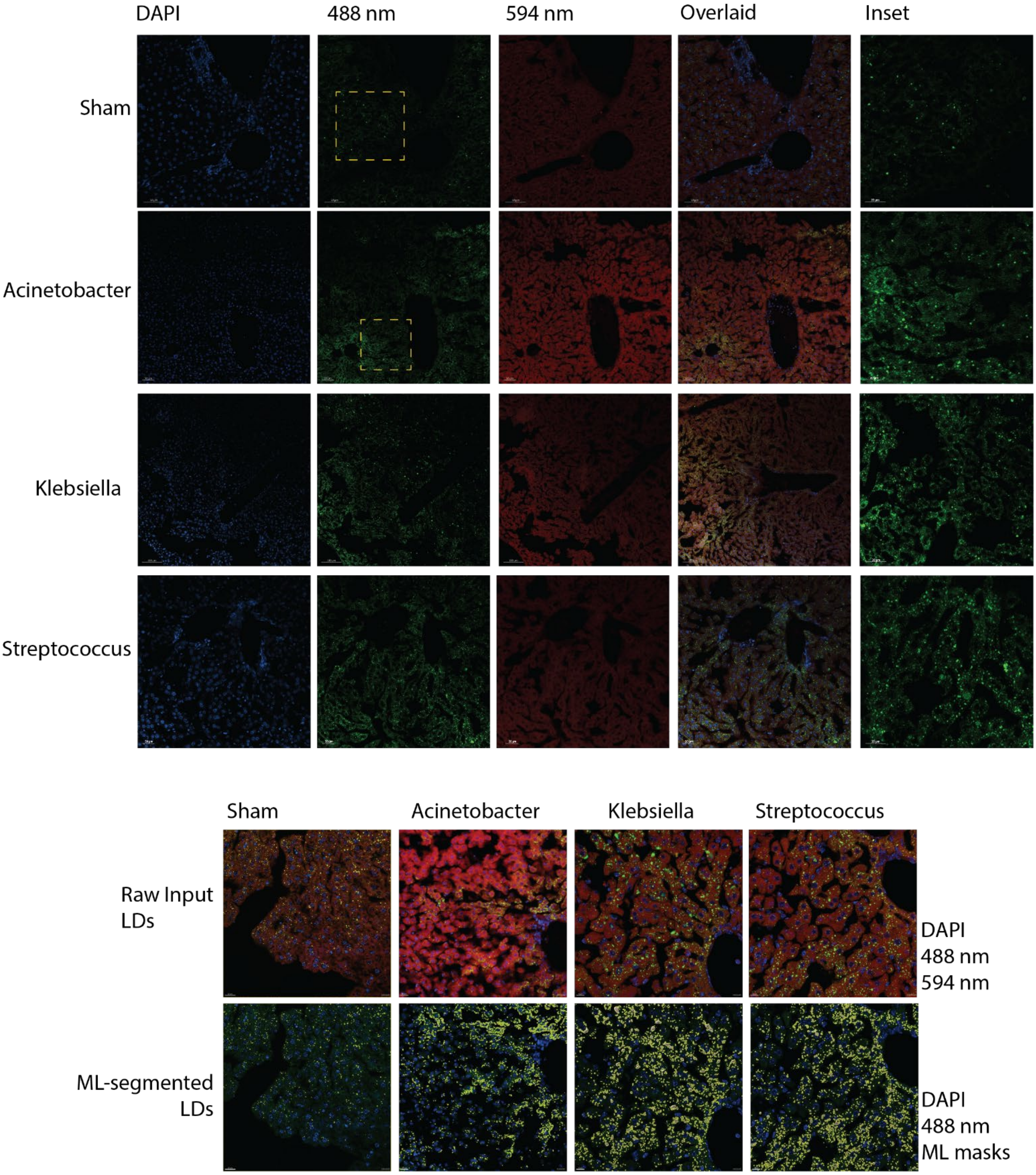


**Figure S5. Airyscan 2 imaging and machine-learning-based segmentation of hepatic lipid droplets following bacterial exposure. (A)** Representative liver tissue fluorescence images from Sham, *A. baumannii*-, *K. pneumoniae*- and *S. pneumoniae*-exposed animals. Images were acquired using a ZEISS LSM 980 confocal microscope equipped with Airyscan 2 detection and reconstructed using ZEISS ZEN software. Maximum intensity projections of reconstructed 3D image stacks are shown for representative tissue visualisation. **(B)** Representative reconstructed fluorescence images and corresponding lipid droplet (LD) segmentation masks generated using machine-learning-based pixel classification. LD masks were imported into Imaris for 3D object-based quantification of individual lipid droplets. Quantitative LD measurements were obtained from reconstructed 3D image stacks. Multiple tissue sections were analysed per condition, with approximately 50 cells sampled per section across vascular and intervening parenchymal regions. Scale bars: 50 µm and 20 µm, as indicated.

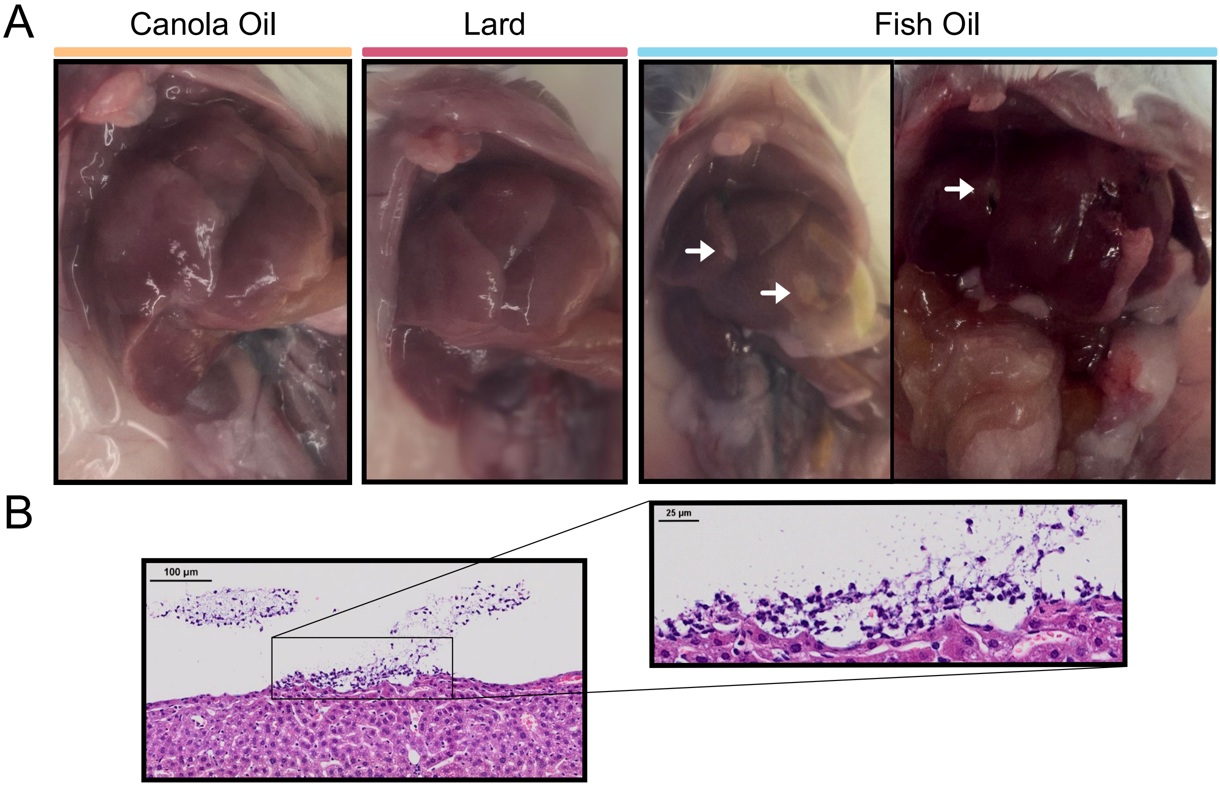


**Figure S6: Observation of superficial liver lesions following *K. pneumoniae* Infection. (A)** At necropsy, the abdominal cavity was opened, and macroscopic abscess-like lesions were observed and photographed on the external hepatic surface of mice infected with *K. pneumoniae* strain SGH10. Representative gross lesions are indicated by white arrows. Lesions were observed on infected livers across diet groups and appeared more abundant in the fish oil group. **(B)** Liver sections were stained with haematoxylin and eosin and scanned under brightfield microscopy using a 40× objective lens. A representative image is presented alongside an enlarged digital inset, with scale bars indicating the scale of each image. Histological examination indicated that these lesions were confined to the superficial aspect of the liver, with no evidence of penetration into the deeper parenchyma. Immune infiltrate, necrotic debris and fibrinous exudate were associated with these foci, consistent with fibrinosuppurative inflammation of the hepatic capsule.
